# Human commitment to goals and subgoals is supported by distinct progress momentum signals in the brain

**DOI:** 10.64898/2026.12.19.775509

**Authors:** Sneha Aenugu, Julia Simon, John O’Doherty

## Abstract

Human goal pursuit is characterized by a remarkable capacity for persistence, yet requires flexibility when ongoing behavior ceases to be advantageous. What neural computations reconcile these competing demands? Using functional neuroimaging and a freely navigated hierarchical goal-pursuit paradigm, we identify progress momentum as a candidate computation underlying human persistence. Progress momentum, which integrates accumulated progress with the experienced rate of progress, outperforms competing accounts, including prospective valuation, in explaining behavioral choices and predicts neural activity in ventromedial prefrontal cortex (vmPFC) beyond shared task controls. We further trace a neural architecture for progress momentum computations across the goal hierarchy. Whereas medial frontal, parietal, and striatal regions represent goal progress momentum between successive decisions, frontal pole represents subgoal progress momentum during action selection. This hierarchical organization extends beyond valuation: goal progress momentum prediction errors are represented predominantly in vmPFC and striatum, whereas subgoal progress momentum prediction errors engage anterior cingulate, insular, and frontopolar regions. The frontal pole additionally represents the progress momentum of competing goals and subgoals, highlighting its potential role in monitoring alternatives across the goal hierarchy. Moreover, stronger neural encoding of progress momentum is associated with distinct behavioral tendencies toward persistence and switching, suggesting that progress momentum regulates rather than simply promotes persistence. Together, our findings suggest that the brain employs a common computational principle across partially distinct neural systems to regulate persistence throughout the goal hierarchy. Progress momentum thus provides a computational framework for understanding how stability and flexibility emerge in human goal-directed behavior.

## 1 Introduction

The ability to sustain commitment to a goal is fundamental to human behavior, allowing us to accomplish goals whose rewards may lie far in the future. Yet, the same capacity for commitment can become maladaptive when changing environmental contingencies render an ongoing goal no longer worth pursuing. Humans exhibit a remarkable tendency to overpersist with goals even when switching to an alternative would be more advantageous, and even in the absence of explicit sunk costs [1, 2]. This tendency is not uniform but varies systematically with how much progress has been made toward a goal and how rapidly that progress has been achieved. These observations raise a fundamental question about the computational basis of goal commitment: how does the brain integrate the history of goal pursuit to sustain commitment when it is beneficial, while retaining the flexibility to disengage when circumstances change?

We previously proposed a computational framework, termed *progress momentum*, that accounts for these seemingly opposing tendencies in human goal pursuit [1, 3]. The central idea is that the progress momentum of a goal—the subjective value assigned to continuing its pursuit—is determined not simply by how close one is to completing the goal, but also by how successfully one has been progressing toward it. Specifically, progress momentum is computed as the product of accumulated goal progress and an experience-dependent estimate of the rate of progress. As a goal is successfully pursued, it builds momentum that can sustain commitment even after environmental conditions change to favor an alternative goal, thereby giving rise to overpersistence. However, repeated failures to make progress gradually diminish momentum, reducing the value of continued pursuit and eventually facilitating switching (Figure 1A-C). Unlike valuation schemes based solely on accumulated progress or progress rate, progress momentum captures both the cumulative influence of past successes on commitment and the dynamic adjustment of commitment in response to ongoing experience (Figure 1D). Moreover, by estimating progress momentum directly from experience, momentum provides a computationally parsimonious alternative to prospective planning. Whether the brain implements such a computation to regulate goal commitment remains an open question.

**Figure 1:**
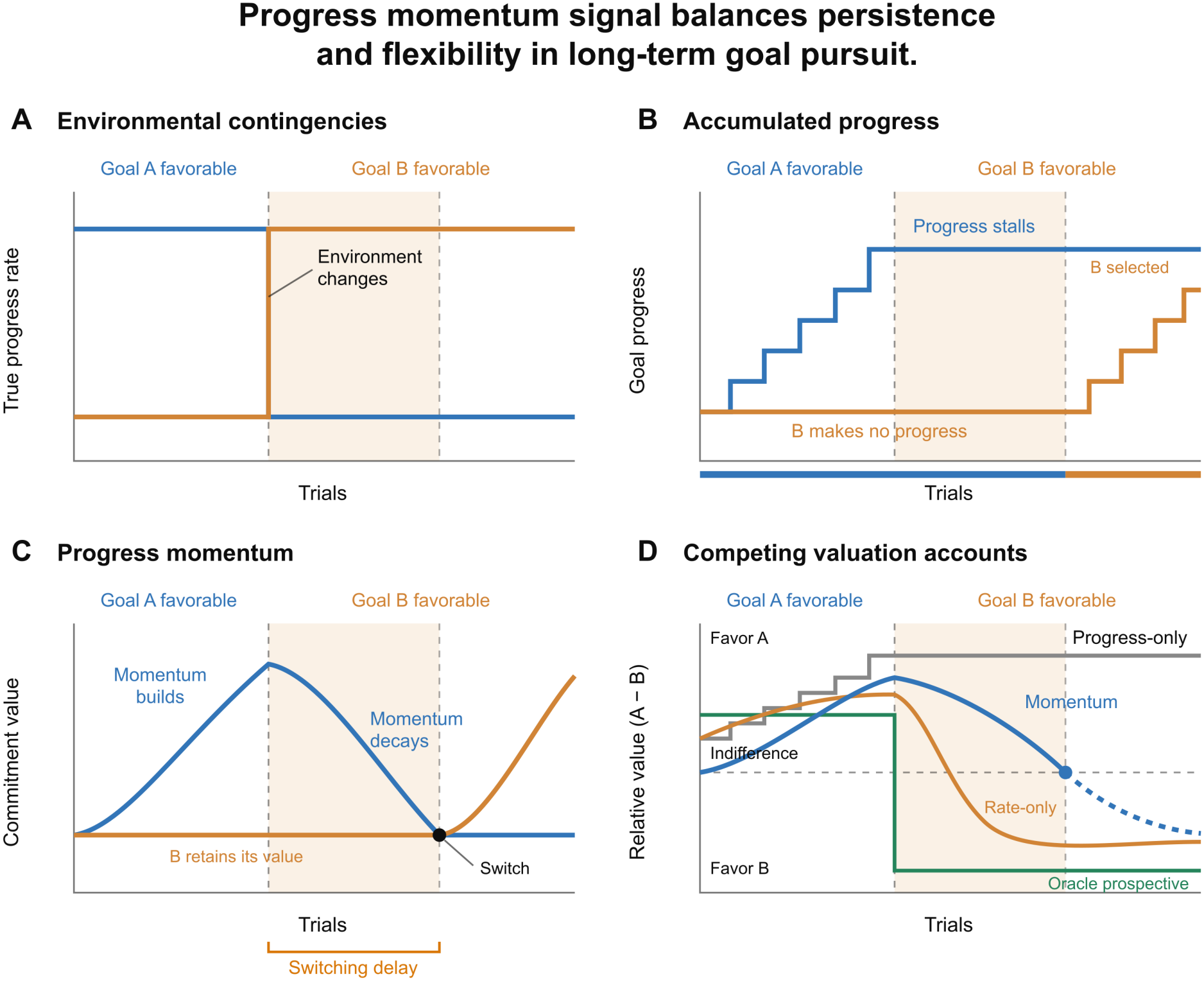
Progress momentum signal balances persistence and flexibility in long-term goal pursuit. Schematic illustration. **A**. Environmental contingencies change from favoring Goal A to favoring Goal B. **B**. Progress accumulates while a goal is pursued and stalls when progress is no longer made. **C**. Progress momentum builds with progress and decays after conditions deteriorate, sustaining persistence before a delayed switch to the alternative goal. Shading marks the interval between the environmental change and the switch. **D**. Momentum, progress-only, rate-only, and oracle prospective accounts yield different relative value estimates and switching dynamics.

Recent evidence implicates the ventromedial prefrontal cortex (vmPFC) in sustaining commitment during extended goal pursuit. Holton and colleagues [4] found that vmPFC activity tracked accumulated goal progress even between successive decisions, with the strength of this representation predicting individual differences in both overpersistence and selective attention toward the current goal. Furthermore, damage to vmPFC reduced the tendency to overpersist, providing causal evidence for its role in goal commitment. However, the computational nature of the signal through which vmPFC sustains commitment remains unclear. Given that accumulated progress is a key constituent of progress momentum, the progress-related activity observed in vmPFC could reflect an underlying momentum signal. Critically, however, the computational models considered in that study were not designed to capture the mechanism giving rise to overpersistence itself, which was instead characterized as a deviation from a prospective model of goal pursuit. It therefore remains unresolved whether the vmPFC signal reflects progress momentum, accumulated progress per se, or some other progress-dependent computation. A distinctive prediction of the momentum hypothesis is that commitment-related activity in vmPFC should depend not only on accumulated progress but also on the experienced rate of progress, thereby dynamically reflecting the changing value of continued goal pursuit even when accumulated progress remains unchanged.

The computational problem of regulating goal commitment becomes particularly interesting in the context of hierarchical behavior, where the pursuit of a higher-level goal involves the pursuit of multiple constituent subgoals. In our previous behavioral work, we showed that progress momentum accounts for commitment not only toward higher-level goals but also toward the subgoals embedded within them [3]. This suggests that momentum may constitute a general computational principle for regulating commitment across the goal hierarchy. Critically, however, commitment at different hierarchical levels need not evolve in tandem: an individual may remain committed to an overarching goal while disengaging from a subgoal toward which progress has stalled. The ability to flexibly reorganize behavior within a goal while maintaining commitment to the goal itself therefore requires commitment to be independently regulated across hierarchical levels. This raises the question of whether the brain implements momentum computations within a common valuation system across the hierarchy or within distinct neural systems that allow goal and subgoal commitment to be independently modulated.

Understanding how the brain implements progress momentum requires going beyond identifying neural correlates of progress momentum to characterizing the broader computational architecture that supports it. For momentum to regulate hierarchical goal pursuit, the brain must construct progress momentum estimates for goals and subgoals, dynamically update these estimates through experience, and monitor the values of competing commitments. Converging evidence suggests that frontal circuits represent the constituent variables necessary for the first of these computations. In mice performing structured sequences of goals, neurons in the medial frontal cortex were found to tile progress toward a goal, providing an abstract representation of the animal’s position within an unfolding behavioral sequence [5]. Complementing these findings, recent recordings in monkeys identified temporally extended representations of progress rate in the midcingulate cortex and task-dependent representations of progress rate in the lateral prefrontal cortex [6]. Furthermore, Grossman and colleagues identified neural representations of latent subgoal states and decision values derived from hierarchical task structure in the human prefrontal cortex [7]. Although these findings establish that the brain represents information relevant to hierarchical momentum computations, whether these variables are integrated into momentum-based commitment signals that regulate persistence at different levels of the goal hierarchy remains unknown.

A defining feature of momentum-based commitment is that it is not static but continuously evolves with the experience of pursuing a goal. Of particular interest is how the brain revises commitment when accumulated progress remains unchanged, as occurs during repeated unsuccessful attempts to advance toward a goal. Within our computational framework, this is achieved through momentum prediction errors that update progress momentum estimates at both goal and subgoal levels, providing a mechanism through which sustained commitment can gradually give way to disengagement. Previous studies have identified neural substrates that could support such hierarchical learning computations. Ribas-Fernandes and colleagues reported subgoal-related prediction errors in the anterior cingulate cortex and nucleus accumbens [8], while subsequent work identified representations of both goal- and subgoal-related prediction errors across medial frontal regions [9]. However, whether hierarchical prediction-error computations extend to the updating of momentum-based commitment, rather than the learning of conventional reward or subgoal values, remains unresolved. Characterizing these computations is critical for understanding how the brain dynamically adjusts commitment across the hierarchy before goals or subgoals are completed.

The behavioral consequences of these momentum updates, however, depend on how the revised progress momentum compares with that of competing goals and subgoals. A decline in the momentum of an ongoing subgoal may favor switching to another subgoal while leaving commitment to the overarching goal intact, whereas a decline in goal progress momentum may favor a more extensive reorganization of behavior. The neural implementation of hierarchical momentum therefore also requires a mechanism for monitoring competing commitments at different levels of the hierarchy. Previous research has implicated the frontopolar cortex in maintaining alternative courses of action and coordinating behavior across competing goals [10, 11]. In particular, Boorman and colleagues demonstrated that frontopolar activity tracks the relative advantage of an alternative course of action, with individual variability in this representation predicting switching behavior [12]. Within the momentum framework, however, the attractiveness of an alternative is shaped not only by its current prospects but also by the history of progress toward it. Whether frontopolar cortex maintains such momentum-based representations of alternative commitments, and whether these representations are distinct across hierarchical levels, remains an open question. Resolving this question would help elucidate how momentum computations translate into flexible reorganization of hierarchical behavior.

Here, we investigate the neural computational architecture underlying progress momentum using functional neuroimaging in conjunction with a hierarchical goal-pursuit paradigm, in which participants freely regulate their commitment toward competing goals and subgoals under changing environmental contingencies. Our primary hypothesis is that the commitment-related activity previously identified in vmPFC reflects a momentum-based valuation process, rather than a representation of accumulated progress per se or prospectively computed goal value. To adjudicate between these possibilities, we directly compare competing computational accounts of goal commitment in their ability to explain both human behavior and neural activity. We further investigate whether momentum constitutes a common computational principle implemented through distinct neural systems for regulating commitment at different hierarchical levels. Specifically, we characterize the neural representations of progress momentum estimates, the prediction errors through which these estimates are updated, and the monitoring of competing commitments across the goal hierarchy. Finally, we examine whether individual differences in these neural computations account for variability in hierarchical persistence and switching behavior. By tracing the neural architecture of progress momentum, we aim to uncover the computational principles through which the brain reconciles the competing demands of persistence and flexibility in hierarchical goal pursuit.

## 2 Results

### 2.1 Task and behavior

We designed a game with hierarchically organized goals derived from [3], in which participants could freely select subgoals to pursue any of the high-level goals in the game. In the game, participants act as construction agents and can acquire any of four available resources — *glass, metal, stone*, and *concrete* — to build one of three construction projects: a *spaceship*, an *observatory*, or a *house*. Each construction project requires resources in specific proportions. For instance, a spaceship requires three glass and three metal items, yielding the two extended subgoals *get 3 glass* and *get 3 metal*. Figure 2 shows the resource requirements for the different projects.

**Figure 2:**
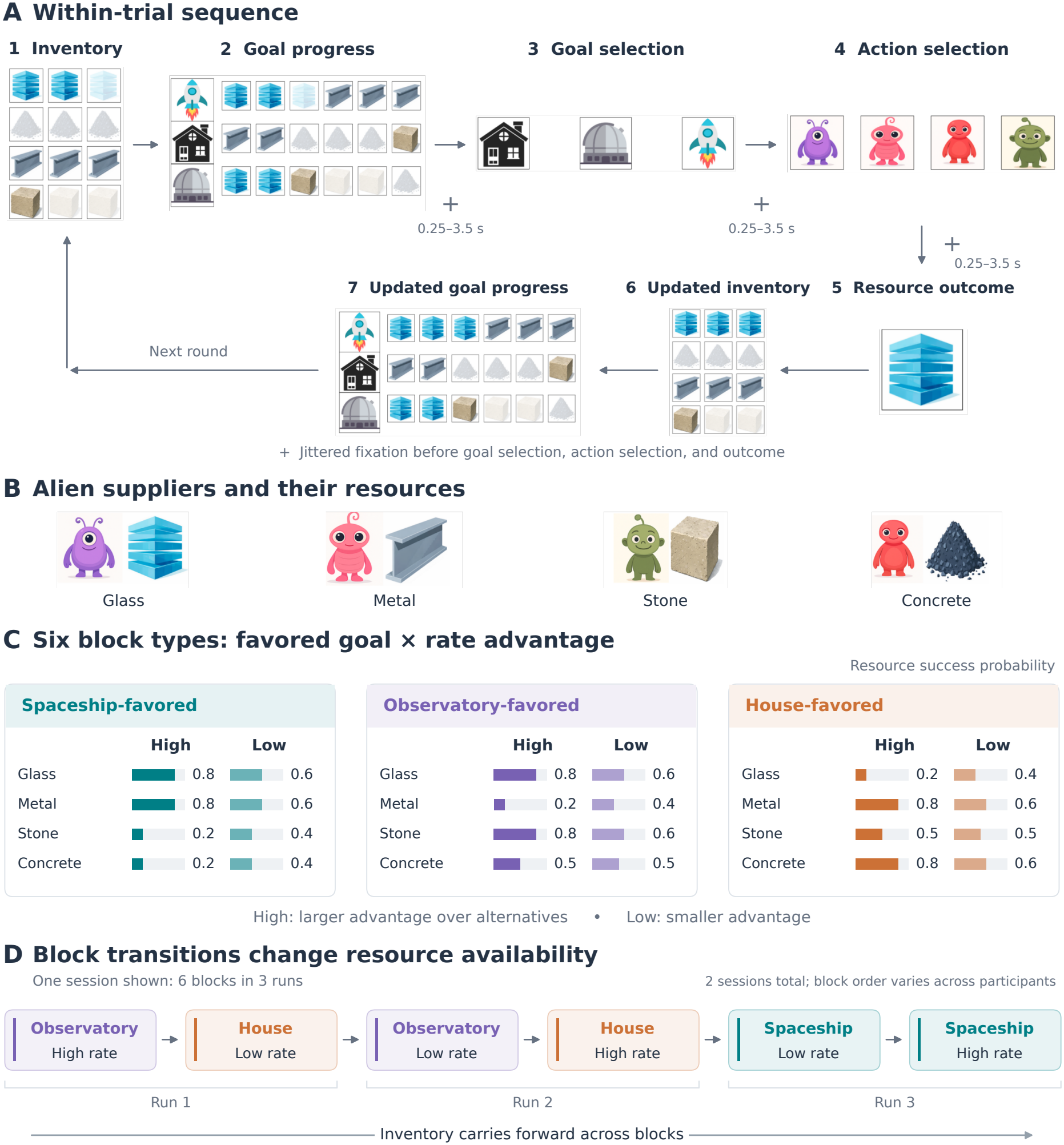
Hierarchical goal pursuit task. A. Task frames show inventory, goal progress, goal selection, action selection, resource outcome, updated inventory, and updated goal progress. Numbered arrows indicate presentation order and the return to the next round. Fixation intervals precede goal selection, action selection, and outcome (0.5–3.5 s in the task design). The illustrated outcome adds one glass item. **B**. Example alien–resource mappings. The shared inventory supports multiple goals; resources are spent when a goal is completed. **C**. Six block types combine three favored goals with high or low relative rate advantage. Bars and numbers show resource success probabilities. High conditions provide a larger advantage for the favored goal over alternatives; low conditions provide a smaller advantage. **D**. One participant’s session is shown, containing six blocks grouped into three runs of two blocks each. Participants completed two sessions (12 blocks total); block order varied across participants. Inventory carries forward across boundaries while resource probabilities change. Transitions can change the favored goal or alter its rate advantage.

To play the game, participants progress through the steps described in Figure 2A. Participants are provided with a resource inventory that can hold up to three resources of a given type. At the start of each round, participants are shown the inventory status and the progress made toward each goal using the resources currently in the inventory (*outcome epoch*). Based on this information, participants select one of the three goals (*goal selection epoch*), after which they select a specific resource by choosing among four aliens (*action selection epoch*). Each alien is associated with a specific resource, a mapping that participants practice prior to the start of the game.

Aliens supply resources stochastically, and resource probabilities shift across blocks (approximately every 30 rounds). We implemented six block types in the game, shown in Figure 2C, with each block favoring pursuit of a particular goal based on the prevailing resource probabilities (the dominant goal within the block). Accumulated resources carried forward across block boundaries (Figure 2D). When a transition changed the dominant goal, participants therefore faced a conflict between persisting with the current goal — in which progress had already been made — and switching to the newly favorable goal. Other transitions changed the rate advantage while retaining the same dominant goal.

#### Participants’ goal and subgoal selections show sensitivity to rates of progress

Across two game sessions comprising 12 blocks, participants selected the dominant goal within each block with a high probability (Figure 3A). We additionally implemented a high–low manipulation within blocks: in the high condition, the advantage of the dominant goal over the best alternative goal was greater than in the low condition. Participants showed a stronger preference for the dominant goal in the high condition relative to the low condition (Figure 3B). These findings indicate that participants were sensitive to relative rates of progress across goals within blocks. Pooling across goals, an exploratory choice model also found that participants were more likely to select subgoals with higher resource success probabilities after adjusting for parent-goal rates, progress, choice repetition, and participant resource preferences (*p* = 0.0027; Figure 3C; see Methods 4.3).

**Figure 3:**
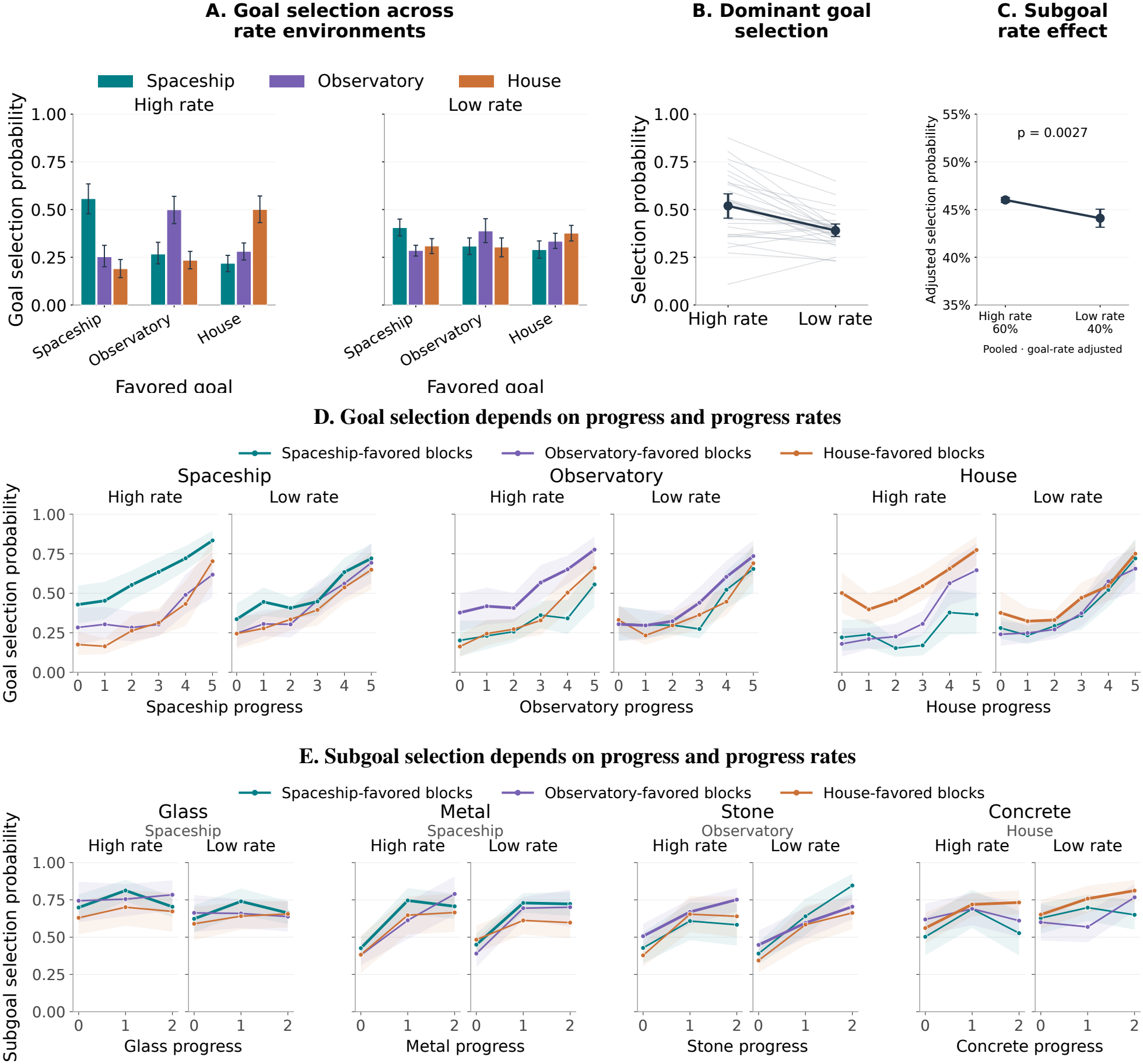
Goal and subgoal choices reflect progress and progress rates. A. Bars show the probability of selecting each goal (y-axis; colors) across environments favoring different goals (x-axis), separately for high- and low-rate conditions. Participants preferentially selected the favored goal. **B**. Favored-goal selection probability (y-axis) was greater in the high- than low-rate condition (x-axis), indicating sensitivity to its relative rate advantage. Gray lines connect individual participants; dark points show group means. **C**. Model-adjusted subgoal selection probability (y-axis) was higher at 60% than 40% resource success probability (x-axis), controlling for parent-goal rates and other covariates (expanded y-axis). **D**. Goal selection probability (y-axis) generally increased with the number of resources collected toward that goal (x-axis; 0–5 of six required resources), with differences across rate environments. **E**. Resource selection probability conditional on the chosen parent goal (y-axis) showed a weaker, resource-dependent increase with subgoal progress (x-axis; 0–2 of three required resources). In D and E, paired panels show high- and low-rate conditions; curve colors identify the goal favored by the environment, and thicker curves indicate environments favoring the plotted goal or parent goal. Error bars and shading indicate 95% confidence intervals: participant-bootstrap intervals in A, B, D, and E, and delta-method intervals in C (*n* = 29).

#### Participants’ goal selections are influenced by goal and subgoal progress

In addition to being sensitive to rates of progress, participants’ goal selections were influenced by accumulated goal progress. Figure 3D shows goal selection probabilities as a function of accumulated progress across all six rate environments, with high- and low-rate conditions displayed side by side for each goal. Selection probability generally increased with progress, while differences between environments were more pronounced in the high-rate conditions. We observed a similar, though weaker, trend for subgoal selections. Figure 3E shows subgoal selection probabilities conditional on the chosen parent goal for resources with a target requirement of three items. Adjacent high- and low-rate panels reveal progress-related increases that vary across resources and rate environments. Subgoal selections were more complex because actions to pursue subgoals (‘collect one glass resource’) could be shared across different goals (spaceship and observatory). A subgoal associated with a resource could therefore be ‘in progress’ for one goal while already ‘finished’ for another, creating conflicts during goal selection and dampening the influence of subgoal progress on subgoal choices. Nevertheless, subgoal selections also exhibited an overall preference for progress. Across subgoals, selection probability increased by an average of 17.9 percentage points between zero and two collected resources (95% CI: 12.9–23.2), consistent with an overall preference for progress.

Participants thus demonstrate a mix of stability and flexibility in goal commitment, with stable persistence across goals and subgoals to ensure steady progress, and flexible persistence to facilitate switching of goals based on environmental conditions. Goal and subgoal commitment are also dynamically modulated by goal progress and rate of goal progress throughout goal pursuit. We introduced the computational construct, progress momentum, to explain human commitment patterns in extended goal pursuit, which we validate with behavioral and neural data in the next section.

### 2.2 Progress momentum accounts for behavioral and neural patterns of goal pursuit in humans

Participants’ persistence patterns in relation to goal progress can potentially be explained through prospective computations. Participants could assign higher value to goals with greater progress because such goals are closer to completion and, consequently, to reward. We introduced an alternative account of goal valuation that avoids computationally expensive prospective planning while still approximating time-to-goal completion using parsimonious, model-free computations [1, 3]. Specifically, we introduced the concept of *goal progress momentum*, defined as the product of accrued goal progress and the current rate of progress toward that goal.

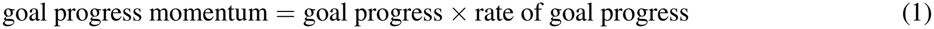

Likewise, in a hierarchical setting, subgoal progress momentum is defined as the product of subgoal progress and the rate of subgoal progress. Goal and subgoal progress momentum values can be updated throughout goal pursuit using reinforcement signals derived from changes in progress following goal-directed actions. These momentum values are updated through momentum prediction error signals computed using a temporal difference learning rule applied to the momentum function, an algorithm termed hierarchical TD-momentum (see Methods 4.4 for model details).

#### Progress momentum valuation for goals and subgoals accounts for behavioral patterns of hierarchical commitment in humans

We considered the variant of the hierarchical momentum model, *TD-momentum-alt-goal* from [3] (see Methods 4.4), where alternative goal values are also updated whenever the currently selected subgoal identity is shared between two goals.

We compared the progress momentum hypothesis against alternative accounts of goal and subgoal selection (see Methods: Alternative hypotheses). The *Prospective* model values goals and subgoals by discounting future rewards according to their estimated time to completion. *TD-persistence* uses learned resource probabilities, valuing goals by their least probable required resource and subgoals by their own resource probabilities. The *Retrospective* model values proximity to completion based on the number of resources still required, whereas *Progress* uses the fraction already collected; neither incorporates resource probabilities. We generated competing hierarchical models by mixing strategies at different levels of the goal hierarchy, say combining momentum-based goal valuation with TD-persistence or prospective subgoal valuation. Finally, the nonhierarchical *Resources* model selects resources by their acquisition probabilities, independently of the chosen goal.

The hierarchical progress momentum model (*TD-momentum-alt-goal (G, SG*)) with progress momentum applied at both goal and subgoal levels best accounted for aggregate participant goal and resource selections in a Bayesian Information Criterion (BIC) based comparison of choice data in the game (Table 1). The best-performing momentum model also qualitatively reproduced participants’ aggregate patterns of goal and subgoal selections as a function of progress in group-level simulations using parameters fit to individual participants (supplementary Figure A4 and Figure A5). Furthermore, participant-specific momentum model parameters accounted for individual differences in goal and subgoal switching tendencies (Table A1).

**Table 1:**
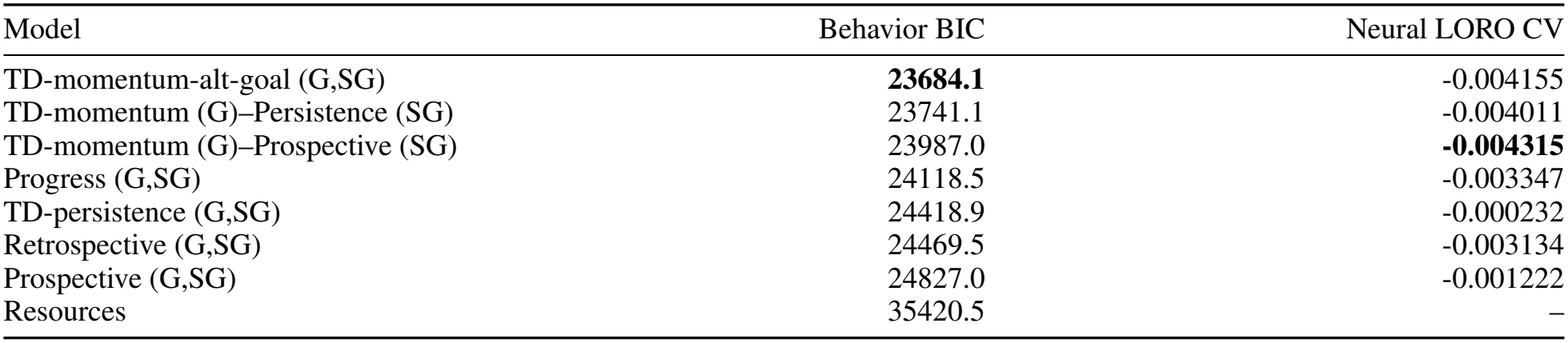
Behavioral and neural model comparison. Behavioral values are aggregate choice BIC scores. Neural values are the mean participant log ratio of held-out mean squared error (MSE) to task-only baseline MSE in joint Goal/Action/Outcome leave-one-run-out cross-validation (*n* = 29, excluding subjects 22 and 23). Lower values are better; negative neural scores indicate improvement over the shared task-only baseline. Bold marks the lowest score in each metric, not statistical significance.

| Model | Behavior BIC | Neural LORO CV |
|---|---|---|
| TD-momentum-alt-goal (G,SG) | **23684.1** | -0.004155 |
| TD-momentum (G)–Persistence (SG) | 23741.1 | -0.004011 |
| TD-momentum (G)–Prospective (SG) | 23987.0 | **-0.004315** |
| Progress (G,SG) | 24118.5 | -0.003347 |
| TD-persistence (G,SG) | 24418.9 | -0.000232 |
| Retrospective (G,SG) | 24469.5 | -0.003134 |
| Prospective (G,SG) | 24827.0 | -0.001222 |
| Resources | 35420.5 | – |

Overall, we show that progress momentum offers a good account of behavioral patterns of hierarchical commitment in humans, both in aggregate choice likelihood and also in explaining behavioral signatures, both at the aggregate and the individual level. Now, we investigate the efficacy of the progress momentum hypothesis in accounting for neural activation patterns of goal valuation.

#### Progress momentum signals predict vmPFC activity beyond shared task controls

We next asked whether progress momentum explains vmPFC activity better than alternative accounts of goal valuation. We compared chosen-goal value signals generated by the momentum variants and the competing goal valuation models introduced above. We evaluated these signals in a spherical central vmPFC ROI (5-mm radius; MNI coordinates (−2, 40, −4)), centered on a subjective-value peak identified in a previous meta-analysis [13]. For each model, we jointly fitted its value signals at goal selection, action selection, and outcome, allowing separate coefficients for each epoch and including identical task-event controls. We then tested how well each model predicted vmPFC activity in a held-out run, relative to a baseline containing only the task-event controls. Regression parameters and regularization were learned using training runs only.

In leave-one-run-out cross-validation, the three momentum variants improved prediction over the task-only baseline (Holm-adjusted *p* = 0.0338, 0.0429, and 0.0365 for *TD-momentum-alt-goal (G,SG), TD-momentum (G)– Persistence (SG)*, and *TD-momentum (G)–Prospective (SG)*, respectively). The momentum model with prospective subgoal valuation (*TD-momentum (G)–Prospective (SG)*) had the lowest mean neural score (Table 1). However, while momentum variants had lower mean neural scores than the progress model, their differences from the progress signal were not statistically significant across participants. To further dissociate the explanatory strength of the progress momentum signal from the progress signal, we compared the two variants under Bayesian model selection, which we return to in a later section.

The momentum variants that differed in the subgoal valuation mechanism were not significantly different from one another, although prospective subgoal values had a slightly lower mean neural score than the other two variants. It is likely that the vmPFC activity is not an ideal discriminator for the subgoal valuation mechanism, a point to which we return in a later section.

To examine whether vmPFC activity shows a pattern consistent with the sustained valuation illustrated in Figure 1, we extracted BOLD time series spanning 40 s before and after each goal onset, truncating each segment at goal switches. We grouped these segments within participants into low, middle, and high progress momentum tertiles derived from *TD-momentum-alt-goal (G,SG)*. The resulting time courses showed higher vmPFC activity in the high-momentum tertile than in the lower tertiles across successive decisions during continued goal pursuit (Figure 4A). This descriptive pattern is consistent with sustained momentum-related valuation, although it does not establish that this activity maintains goal commitment.

**Figure 4:**
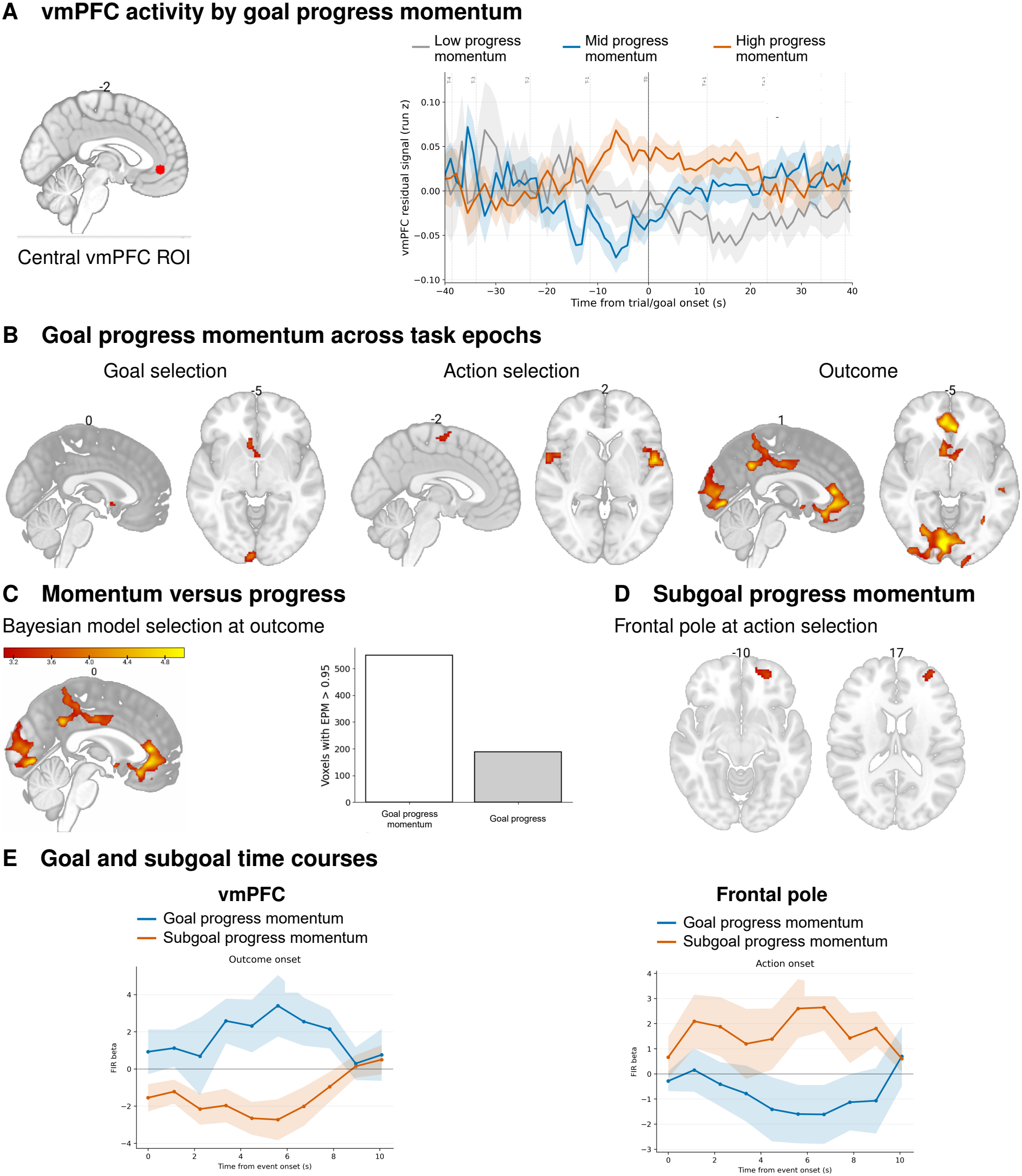
Neural representations of goal and subgoal progress momentum. A. Central vmPFC ROI and extended trial time course grouped by chosen goal progress momentum tertile. **B**. Whole-brain GLM maps for chosen goal progress momentum at goal selection, action selection, and outcome. **C**. Outcome-epoch map and Bayesian model comparison of goal progress momentum versus goal progress; most qualifying vmPFC voxels favor momentum. **D**. Chosen subgoal progress momentum in frontal pole during action selection. **E**. FIR time courses for chosen goal and subgoal progress momentum in central vmPFC (outcome onset) and left frontal pole (action onset).

Together, the behavioral comparisons favor the progress momentum account, while the vmPFC activity patterns provide convergent support without conclusively distinguishing momentum from accumulated progress alone. We next mapped goal and subgoal progress momentum across brain regions and task epochs and tested whether these signals explain neural activity beyond progress alone.

### 2.3 Distinct goal and subgoal progress momentum signals in the brain at different stages of goal pursuit

To identify neural correlates of goal and subgoal progress momentum, we modeled both signals jointly across task epochs in a single general linear model (GLM), alongside choice perseveration, stay/switch indicators, and prediction errors. Because accumulated progress is strongly correlated with progress momentum (*r* ≈ 0.8), we omitted it from this GLM to estimate momentum-related activity without requiring the two predictors to explain separable variance. This model therefore identifies activity associated with progress momentum but does not establish its specificity relative to progress; we addressed that distinction in a subsequent model comparison. Regressors were time-locked to the relevant task epochs, with goal- and action-selection reaction times (RTs) used as the corresponding event durations. Temporal jitter supported estimation of epoch-specific effects, and modeling the epochs separately yielded similar results. Full model specifications are provided in Methods 4.7 and Table 3.

#### Goal progress momentum correlates in vmPFC, striatum, PCC, and precuneus during outcome

We found robust associations between chosen-goal progress momentum and activity in vmPFC, striatum, posterior cingulate cortex, and precuneus during the outcome epoch (Figure 4B). Activity in these regions increased with the model-derived momentum of the currently pursued goal, linking outcome-related responses to a quantity that integrates accumulated progress with the experienced rate of progress. This pattern is consistent with the representation of an ongoing goal’s value as new outcomes become available, rather than solely at the moment of goal selection.

However, to determine whether the observed activations reflected momentum-based value beyond just correlations with goal progress, we constructed an alternative GLM in which goal progress momentum was replaced by goal progress. We then compared the two models within the union mask of activations from both GLMs using Bayesian model selection (Figure 4C). The majority of voxels favored the momentum model, suggesting that these regions encode progress momentum computations extending beyond goal progress alone.

During the goal probe epoch, only the striatum significantly encoded chosen goal value, whereas during the action selection epoch, goal value signals were observed primarily in motor cortex. In a separate GLM, we modeled goal and action RTs as independent regressors rather than as durations of the value regressors. Under this specification, striatal value signals were no longer significant, suggesting that the original striatal effects may reflect processes evolving over the decision interval, such as value accumulation, motivational vigor, or other RT-related computations [14, 15] (supplementary Figure A7A). In contrast, cerebellar representations of goal value emerged after accounting for RT, suggesting a value signal that is relatively invariant to decision time, potentially reflecting anticipatory valuation at stimulus onset (supplementary Figure A7A). Goal and action RTs themselves were associated with widespread activations across PCC, precuneus cortex, motor cortex, cerebellum, parietal cortex, and visual cortex (supplementary Figure A7C). Consistent with the RT interpretation, motor cortical representations of goal value also disappeared after accounting for RT effects.

During the goal probe epoch, vmPFC showed significant activations associated with goal-choice perseveration (supplementary Figure A7B), suggesting a representation of policy bias favoring persistence with the currently active goal. This finding is consistent with previous accounts implicating vmPFC in heuristic and policy-based decision strategies [16–18]. One possible interpretation is that medial frontal and parietal regions encoding goal progress momentum during outcome processing may support persistent goal states represented within vmPFC, thereby facilitating continued commitment to ongoing goals.

#### Subgoal progress momentum correlates in frontal pole during action selection

We observed significant activations for chosen subgoal value only during the action selection epoch, localized primarily to the frontal pole. These activations did not survive when RT was modeled as a separate regressor rather than as regressor duration, suggesting that subgoal value computations may evolve during the decision interval within frontal pole regions. The absence of robust vmPFC activity during action selection may reflect the joint modeling of partially collinear goal and subgoal value signals within the same GLM. Consequently, the absence of significant vmPFC or striatal effects cannot be interpreted as evidence against subgoal value coding in these regions. Nevertheless, the frontal pole reliably encoded subgoal value over and above goal value, providing evidence for distinct subgoal value representations.

We further visualized the time course of event-related BOLD responses in two ROIs — central vmPFC and frontal pole — using a finite impulse response (FIR) first-level GLM, using the same parametric regressors as those of the previous model. Figure 4E shows the evolution of GLM beta across distinct stages of the task. The time courses suggested different patterns of goal and subgoal progress momentum encoding, with goal-related effects more prominent in vmPFC during the outcome epoch and subgoal-related effects more prominent in the frontal pole during action selection. vmPFC robustly represents goal progress momentum during the outcome epoch, while frontal pole represents subgoal commitment distinctly from goal commitment during the action selection epoch.

Taken together, these findings provide evidence for distinct neural coding of goal and subgoal progress momentum. Medial frontal and parietal regions encoded goal commitment predominantly during the outcome epoch, whereas frontal pole regions encoded subgoal value selectively during the action selection epoch.

### 2.4 Distinct representations of goal and subgoal progress momentum prediction errors in the brain

#### Goal progress momentum prediction error correlates in vmPFC and striatum

During the outcome epoch, activity in vmPFC, striatum, and frontal pole correlated with model-derived goal progress momentum prediction errors (Figure 5A). These prediction errors quantify discrepancies between expected and updated goal progress momentum, providing a learning signal for revising goal value as outcomes become available. Their neural correlates suggest that these regions track information relevant to updating commitment to the ongoing goal. Together with the chosen-goal value effects, this finding raises the possibility that outcome-related activity reflects both the valuation of the preceding goal choice and computations relevant to subsequent choices.

**Figure 5:**
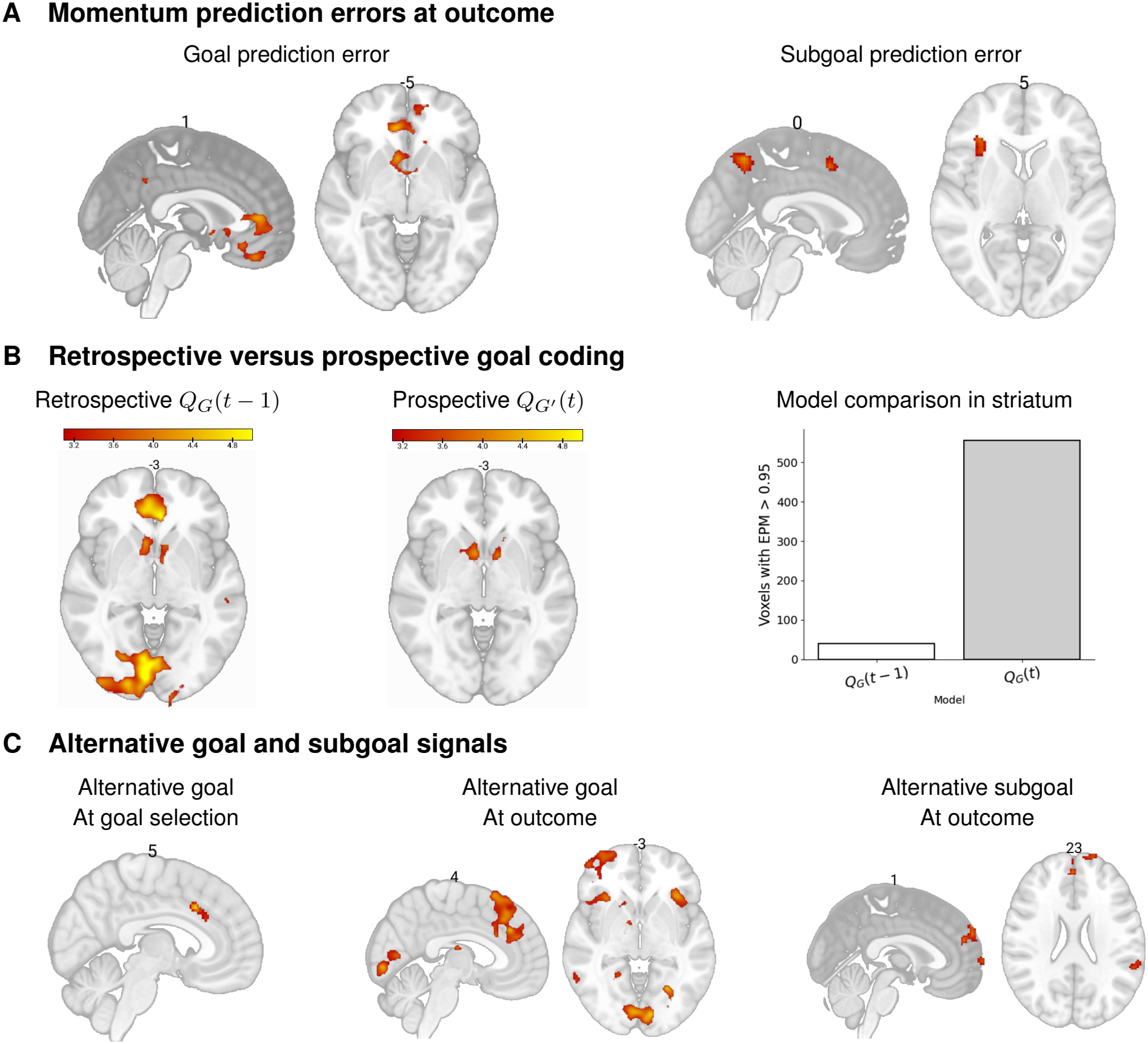
Monitoring active and alternative goals and subgoals. A. Goal progress momentum prediction errors in vmPFC, striatum, and frontal pole; subgoal progress momentum prediction errors in ACC and insula. **B**. Retrospective and prospective goal signals, with Bayesian model selection in the striatum. Most qualifying striatal voxels favor the prospective model. **C**. Alternative goal signals in ACC during goal selection and in frontal pole, ACC, and insula at outcome; alternative subgoal signals in medial frontal pole at outcome. Statistical maps display significant clusters (*p <* 0.05, FWE-corrected).

#### Prospective goal progress momentum coding in the striatum

The presence of both chosen-goal value and prediction-error correlates at outcome motivated us to ask whether activity in these regions also reflected the momentum value of the next goal selected. We therefore tested for prospective goal value 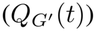, corresponding to the impending choice, rather than retrospective value (*Q*_*G*_(*t* − 1)), corresponding to the preceding choice.

We constructed an additional GLM using the regressors described in Table 3 (Methods 4.7), but with the outcome epoch shifted such that goal and subgoal value signals at outcome corresponded to the succeeding rather than preceding choice. Prediction error regressors were excluded from this GLM because they pertained to the preceding choice. Under this specification, prospective goal value signals emerged selectively in the striatum (Figure 5B, center). Prospective goal coding in the striatum is consistent with accounts of temporal-difference learning in this region [19–21]. Within the momentum framework, values of both currently active and alternative goals could be updated through prediction-error driven learning, potentially accounting for the striatal representation of impending goal value. However, because participants often persisted with the same goal across trials, retrospective and prospective goal values are themselves highly collinear, complicating interpretation of the striatal activations. To dissociate these possibilities, we restricted analyses to a striatal mask and applied Bayesian model selection to compare retrospective and prospective value hypotheses. The majority of striatal voxels favored the prospective value model, supporting the interpretation that the striatum encodes impending goal value [22]. This interpretation is further supported by the observation that only striatum correlated with goal value during the subsequent goal-selection epoch.

The representation of goal prediction errors in vmPFC and striatum and the coding of prospective progress momentum in striatum suggest a role for the striatum and vmPFC in monitoring and updating the progress momentum of active goals.

#### Subgoal prediction errors in ACC, insula, precuneus, and frontal pole

At outcome, activity in ACC, insula [23], precuneus, and frontal pole correlated with subgoal progress momentum prediction errors (Figure 5A, right). The ACC association is consistent with accounts emphasizing discrepancies between expected and observed outcomes [24] and learning about action values under uncertainty [25], here potentially reflecting updates to subgoal valuation. No significant positive effects were observed in medial prefrontal cortex, paralleling evidence that these regions preferentially track goal-level prediction errors when errors at both levels occur simultaneously [9]. Within ACC, positive subgoal prediction-error effects spatially overlapped with negative goal prediction-error effects, suggesting different associations with value updates at the two hierarchical levels.

### 2.5 Lateral vs medial organization of alternative goal vs subgoal progress momentum within the frontal pole

Lateral frontal pole activity tracked the value of best alternative goal progress momentum during the outcome epoch (Figure 5C, center), consistent with previous evidence implicating this region in evaluating alternatives to the current course of action [12, 26]. This interpretation links the present finding to accounts of frontal pole function in maintaining information relevant to potential changes in behavior.

ACC and insular cortex also tracked alternative goal progress momentum during outcome processing, with ACC additionally showing these associations during the goal probe epoch (Figure 5C, left and center). The ACC finding is compatible with accounts emphasizing conflict monitoring and adjustments in cognitive control [27], as higher-valued alternatives may compete with the currently pursued goal. It also relates to hierarchical reinforcement-learning accounts proposing that ACC supports the selection and maintenance of “options”—extended, goal-directed sequences of behavior [28]. From this perspective, alternative-goal value signals could provide information relevant to deciding whether to maintain the current goal-directed sequence or select another. These interpretations remain tentative: alternative-value coding alone does not establish either mechanism. We detected no significant alternative-goal value effects during action selection.

In contrast, medial frontal pole tracked alternative subgoal progress momentum during the outcome epoch (Figure 5C, right). Chosen and alternative subgoal progress momentum effects were localized in nearby regions of medial frontal pole, although they occurred during action selection and outcome processing, respectively (Figure A6). This spatial proximity is consistent with a role for medial frontal pole in evaluating both currently pursued and competing subgoals at different stages of the decision cycle. Such a pattern is broadly consistent with accounts distinguishing lateral frontopolar contributions to the monitoring of competing goals from medial frontopolar contributions to the evaluation of ongoing behavior and its outcomes [11, 29]. It also complements evidence implicating lateral frontal pole in alternative value monitoring [12] and medial prefrontal cortex in subgoal-related learning [8]. Together, our findings raise the possibility that functional specialization within frontal pole extends to the hierarchical level at which alternative values are evaluated, without establishing that chosen and alternative subgoal values share a common neural representation.

Taken together, these findings provide evidence for neuroanatomically distinct monitoring of goals and subgoals, encompassing both currently active and alternative representations. The frontal pole appears to play a central role in this monitoring process by encoding prediction errors as well as values of alternative goals and subgoals. Prior work has implicated frontal pole in branching control [30]— interrupting one task in favor of another. The present dissociation between medial and lateral frontal pole representations suggests a potential hierarchical branching mechanism, in which medial frontal pole supports within-task branching among subgoals, whereas lateral frontal pole supports branching across higher-level goals.

The preceding analyses identified neural signals associated with goal and subgoal progress momentum and the monitoring of alternatives. We next asked whether individual differences in these signals relate to how participants balance persistence with switching during hierarchical goal pursuit. Specifically, we examined whether stronger momentum-related activity was associated with a greater tendency to persist with the current goal—subgoal pair or to switch goals.

### 2.6 Goal and subgoal progress momentum signals are associated with individual differences in switching

In previous sections, we showed that the vmPFC encodes progress momentum for goals, while frontal pole represents progress momentum for subgoals. Meanwhile, in the frontal pole, there is a lateral–medial distinction, with lateral frontal pole coding for alternate goal values, while medial frontal pole represents alternate subgoal value. We next asked whether momentum-related activity within these regions accounts for individual differences in switching tendencies across participants. To address this, we extracted masks from vmPFC (central vmPFC mask from [13]), lateral and medial frontal pole (extraction from a reference atlas). We then correlated momentum-related contrast estimates within these regions with participants’ proportions of goal switching and overall hierarchical persistence (the tendency to persist with a specific goal–subgoal pair; see Table 2).

**Table 2:** Associations between progress momentum signals and individual differences in switching and persistence. Variability in beta estimates from the progress momentum value contrasts accounts for the proportion of switches across individuals. Reported *p*-values are uncorrected for multiple comparisons.

| **Region** | **Contrast beta** | **Task epoch** | **Correlation type** | **Correlation (*ρ*)** | **p-value** |
|---|---|---|---|---|---|
| vmPFC | Chosen goal value | Goal | Goal switching rate | 0.42 | 0.024 |
|  |  |  | Hierarchical persistence | −0.38 | 0.044 |
| Lateral Frontal pole | Alternate goal value | Goal | Goal switching rate | 0.43 | 0.021 |
| Medial frontal pole | Chosen subgoal value | Goal | Goal switching rate | −0.38 | 0.044 |
|  |  |  | Hierarchical persistence | 0.40 | 0.030 |

**Table 3:** GLM for analysis described in section 2.3.

| **Regressors** | **Task epochs** |
|---|---|
| Chosen goal value | goal, action, outcome |
| Best alternate goal value | goal, action, outcome |
| Chosen subgoal value | goal, action, outcome |
| Best alternate subgoal value | goal, action, outcome |
| Chosen goal perseveration | goal, action, outcome |
| Subgoal switch (given goal stay) | goal, action, outcome |
| Goal prediction error | outcome |
| Subgoal prediction error | outcome |

Goal progress momentum signals in vmPFC during the goal onset epoch positively correlated with goal-switching proportions. This finding complements earlier results showing elevated vmPFC activity during stay states together with significant encoding of chosen goal progress momentum and perseveration signals, collectively supporting a role for vmPFC in goal commitment [4]. At the same time, individual variability in momentum-related modulation within vmPFC was associated with greater switching behavior, suggesting that momentum-related signals may be associated with greater flexibility under changing environmental contingencies. This interpretation is consistent with a key property of the momentum framework: its ability to jointly support stability and flexibility in hierarchical control.

By contrast, chosen subgoal progress momentum signals within medial frontal pole positively correlated with the tendency for staying with a specific goal–subgoal pair, indicating stronger hierarchical persistence among participants exhibiting greater subgoal progress momentum representations in this region. Conversely, alternative goal progress momentum signals in lateral frontal pole positively correlated with goal switching rates. Together, these findings suggest potentially different associations with persistence and switching across lateral and medial frontal pole, with medial frontal pole signals associated with maintenance of ongoing subgoal structure and lateral frontal pole signals associated with switching toward alternative higher-level goals.

We also tested other candidate regions implicated in progress momentum encoding and monitoring in the preceding analyses, including PCC, precuneus, and insula, but found no significant associations with switching behavior. This pattern suggests possible roles for vmPFC and frontal pole in linking progress momentum to individual differences in persistence and switching. However, these exploratory associations were uncorrected for multiple comparisons and do not establish regional specificity or a causal role in modulating behavior.

## 3 Discussion

The ability to sustain pursuit of an overarching goal while flexibly reorganizing behavior in its service is fundamental to hierarchical cognitive control [31]. Here, we investigated the computational basis of this ability and its underlying neural architecture. We found that progress momentum, an experience-dependent valuation process that integrates accumulated progress with the rate of progress, better accounted for human patterns of hierarchical persistence than competing computational accounts, including prospective valuation, and predicted neural activity in vmPFC beyond shared task controls. Leveraging this framework, we traced the neural architecture associated with the representation, updating, and monitoring of momentum across the goal hierarchy. Across these computations, we identified distinct patterns of neural representation for goals and subgoals, suggesting that the brain may employ a common computational principle to regulate persistence at different levels of behavioral organization.

Our findings offer a computational interpretation for the role of vmPFC in sustained goal pursuit. Holton and colleagues identified sustained progress-related activity in vmPFC associated with excessive persistence relative to a prospective account of goal pursuit [4]. The present findings suggest that this activity may reflect a dynamically evolving valuation signal rather than accumulated progress per se, providing a computational account of how vmPFC can support both sustained persistence and eventual disengagement. Furthermore, momentum may provide a valuation signal that regulates the preferential allocation of cognitive resources toward the ongoing goal, complementing the attentional account of persistence proposed by Holton and colleagues.

The significance of momentum becomes particularly apparent in hierarchical behavior, where persistence toward an overarching goal must be maintained even as the pursuit of its constituent subgoals is reorganized. Influential accounts of hierarchical cognitive control have emphasized the organization of prefrontal circuits according to the abstraction and temporal structure of behavior [32, 33]. Our findings address a complementary aspect of hierarchical control: how persistence toward goals represented at different hierarchical levels is regulated. Goal progress momentum was predominantly represented in medial frontal and parietal regions and striatum during outcome processing, whereas subgoal progress momentum was represented in frontal pole during action selection. Rather than reflecting a simple anatomical gradient of abstraction, this spatial and temporal organization may reflect complementary computational demands of hierarchical behavior. Goal progress momentum representations between successive decisions may support continuity in the pursuit of an overarching goal, while subgoal progress momentum representations during action selection may regulate pursuit of the more immediate objectives that constitute it. The sensitivity of frontopolar subgoal value representations to reaction-time modeling further raises the possibility that these computations unfold during action selection. Thus, hierarchical cognitive control may involve not only representing and selecting goals at different levels of abstraction but also differentially regulating persistence toward them.

The regulation of persistence across hierarchical levels relates to a central computational problem in hierarchical reinforcement learning: determining when a temporally extended course of action should be continued or terminated [34, 35]. Momentum provides a candidate valuation mechanism for regulating such decisions through experience, requiring that the consequences of ongoing behavior be evaluated at multiple hierarchical levels. Consistent with this requirement, we identified distinct patterns of momentum prediction-error representations, with goal prediction errors predominantly represented in vmPFC and striatum, alongside frontal pole, and subgoal prediction errors represented in ACC, insula, precuneus, and frontal pole. These findings extend previous demonstrations of hierarchical prediction-error computations [9] to the regulation of persistence during ongoing goal pursuit. In particular, subgoal progress momentum prediction errors in ACC may provide information relevant to the reallocation of cognitive control [36], allowing unsuccessful subgoal pursuit to prompt behavioral reorganization without necessarily abandoning the overarching goal. At the goal level, the preferential representation of impending goal progress momentum in striatum, alongside representations of preceding goal progress momentum in vmPFC, suggests complementary contributions to the maintenance and revision of goal values. Striatal computations may contribute to updating valuations relevant for subsequent choices, consistent with the established role of striatum in temporal-difference learning [15, 19, 20].

Whether changes in momentum ultimately lead to continued pursuit or disengagement depends on the value of competing alternatives. Our finding that frontal pole represents the momentum of alternative goals and subgoals extends previous accounts implicating this region in monitoring alternative courses of action, maintaining unresolved goals, and organizing extended behavioral sequences [11, 12, 26, 37]. Importantly, in freely organized hierarchical behavior, the sequence of subgoals is not prescribed, but emerges from the evolving valuation of competing alternatives. Progress momentum thus offers a computational extension of the branching theory of prefrontal function [10, 38], providing a candidate valuation mechanism through which decisions to suspend or resume goal pursuit could be regulated. The representation of alternative momentum at both hierarchical levels raises the possibility that branching control itself operates hierarchically, allowing behavior to be reorganized within an ongoing goal without necessarily disrupting persistence toward it.

The behavioral relevance of this proposed architecture is further suggested by individual differences in momentum-related neural activity. Stronger representations of alternative goal progress momentum in frontal pole were associated with greater goal switching, whereas stronger representations of chosen subgoal progress momentum were associated with greater hierarchical persistence. Interestingly, the strength of goal progress momentum representations in vmPFC was positively associated with goal switching rates, despite previous evidence implicating this region in excessive persistence [4]. This apparent discrepancy can be understood by distinguishing the magnitude of momentum from the strength of its neural representation. Whereas high momentum favors persistence, a stronger neural representation of momentum may reflect greater sensitivity to its fluctuations, including its decline when goal pursuit becomes unsuccessful. Thus, stronger momentum encoding in vmPFC may facilitate disengagement when the value of continued pursuit diminishes. Although switching frequency alone does not establish the adaptiveness of switching decisions, this interpretation speaks to the broader literature on cognitive stability and flexibility [39, 40]. The momentum framework offers a complementary perspective in which stability and flexibility emerge from the dynamic properties of a common valuation process, with hierarchical organization allowing stability at one level of behavior to coexist with flexibility at another.

Why might the brain employ momentum rather than prospective valuation to regulate persistence? Hierarchical organization has long been recognized as a means of reducing the computational complexity of goal-directed behavior through task decomposition [41, 42]. Humans also strategically simplify their representations of tasks to reduce the computational demands of planning [43]. Momentum may offer a complementary source of computational efficiency, not by simplifying the structure of the planning problem but by reducing the need to repeatedly evaluate the future consequences of continued pursuit. From a resource-rational perspective [44], the overpersistence generated by momentum may reflect a trade-off between the computational demands of prospective evaluation and the accuracy of persistence decisions. Nevertheless, the advantage of momentum over the prospective account tested here does not imply that prospective computations are absent during goal pursuit. Indeed, the representation of goal-choice perseveration in vmPFC suggests that persistence may additionally be influenced by heuristic or policy-based processes [16, 17]. Momentum may provide a computationally inexpensive default strategy for regulating persistence, with more elaborate prospective computations recruited when environmental demands warrant them. Understanding how the brain arbitrates between these strategies remains an important direction for future research.

While our findings characterize a functional architecture associated with hierarchical momentum, the precise neuronal mechanisms implementing these computations remain unresolved. Neural model comparisons support incremental prediction of vmPFC activity by momentum signals beyond shared task controls, but do not reliably distinguish momentum from progress or establish the precise operations through which accumulated progress and progress rate are integrated, or whether momentum provides a similarly specific computational account of the other neural representations identified here. Furthermore, the distinct patterns of momentum-related activity do not establish the functional independence or causal interactions of the underlying neural systems. At the level of neural population dynamics, recent computational work has demonstrated how persistent goal states can emerge as dynamical attractors whose stability is modulated by progress momentum [45], complementing theoretical accounts of attractor dynamics in frontal pole [46]. The present findings motivate a hierarchical extension of this account, whereby momentum differentially regulates the stability of neural states associated with goals and subgoals. Such dynamics could enable transitions between subgoal states without destabilizing the overarching goal state. Future electrophysiological investigations could examine how the stability of these states evolves with successful and unsuccessful outcomes and how transitions are coordinated across hierarchical levels.

Finally, the proposed architecture provides a computational perspective on human heterogeneity in persistence. Excessive persistence or premature disengagement may arise from alterations in different components of momentum computations, including the valuation of ongoing goals, the updating of momentum through experience, or the monitoring of competing alternatives. Moreover, these alterations could occur at different hierarchical levels, producing distinct manifestations of behavioral inflexibility or instability. Although the present individual-differences findings warrant replication in larger samples, extending this framework to clinical populations may ultimately help distinguish the computational origins of maladaptive persistence rather than treating it as a unitary behavioral phenomenon.

Together, our findings establish progress momentum as a promising computational framework for understanding human goal pursuit. By tracing the neural architecture of momentum computations, we advance our understanding of how the brain integrates past experience to dynamically regulate persistence in a changing environment. This framework opens new avenues for investigating the computational and neural mechanisms underlying the stability and flexibility of human goal-directed behavior.

## 4 Methods

### 4.1 Experiment and training protocol

Participants performed the task in the fMRI scanner over two back-to-back sessions lasting 40 and 50 minutes, respectively, with a 15-minute break between sessions. In total, participants completed 6 runs across the two sessions, with each run lasting approximately 11 minutes. Before scanning, participants completed a series of training sessions lasting approximately 30–40 minutes.

During the training session, we first introduced the different resources and aliens and instructed participants on the alien–resource mappings. Participants then played an initial training game in which they matched aliens to specific resources for 30 rounds. This game ensured that participants could correctly identify the aliens associated with each resource. We next introduced the different construction projects and the resources required to complete them. Participants then played a second training game in which, given a specific project, they selected aliens to obtain the resources needed to complete the project. In this version of the task, all aliens delivered their associated resources with 100% probability. This training phase ensured that participants understood which resources were required for each project.

In the final stage of training, participants were introduced to the structure of the main game and guided through a walkthrough demonstration of the sequence of events within a trial. Participants then answered a series of quiz questions about the task and proceeded only after answering all questions correctly. Finally, participants completed a sample block of the main game consisting of 15 rounds before entering the scanner to begin the experiment.

In the main game, participants first viewed the resource inventory screen (1 s), followed by the goal progress screen (1 s). The goal progress screen displayed participants’ progress toward each goal given the resources currently held in the inventory. Following a jitter period (randomized 0.5–3.5 s), participants reported their goal selection (*goal selection epoch*). The locations of the goals were displayed horizontally on the screen and shuffled across rounds. Participants responded using keys 1–4, with one randomly blocked key on each round because only three goal options were available. Participants had a maximum of 3 s to make a goal selection; failure to respond within this interval resulted in an instruction prompting them to respond within the allotted time, followed immediately by the onset of the next trial.

After another jitter period (0.5–3.5 s), participants selected a resource by choosing among four aliens displayed horizontally on the screen using keys 1–4 (*action selection epoch*). Alien locations were also shuffled across rounds. Following action selection, another jitter period (0.5–3.5 s) preceded presentation of the resource outcome (0.5 s). After outcome presentation, the updated resource inventory (1 s) and goal progress screens (1 s) were shown sequentially. Throughout the analyses, we treated this sequence — resource outcome, inventory, and goal progress screens — as the *outcome epoch*, lasting a total of 2.5 s. Following an additional jitter period, the next round began with the goal selection phase.

Participants completed 3 runs during the first session, with each run consisting of two game blocks. Each block contained approximately 30 rounds, although the exact number varied depending on participant response times because run duration was fixed.

In the second session, participants were introduced to a new set of aliens, each mapped to a specific resource. During the first 10 minutes of the session, while structural scans were acquired, participants completed an additional training session to learn the new alien–resource mappings. We changed the alien set between sessions to ensure that resource representations were not tied to the visual features of specific aliens, but instead reflected abstract resource representations. For example, participants seeking to collect *glass* selected different aliens across the two sessions. Participants then completed 3 additional runs using the new alien set during the second session. Across both sessions, we obtained, on average, 360 rounds of gameplay per participant.

As a proxy measure of participant engagement, we computed goal–action congruence for each trial and calculated the overall proportion of trials in which participants selected resource actions congruent with their chosen goals. A resource selection was classified as incongruent if the selected resource was not required for the chosen goal, or if the subgoal requirement for that resource had already been satisfied.

### 4.2 Participants

We recruited 33 participants from the Greater Los Angeles area through the Chen Participant Center participant pool. Four participants were excluded from the study, resulting in a final sample of *n* = 29 participants for analysis. Two participants were excluded for failing to meet the engagement criterion. Specifically, we computed goal–action congruence for each participant and applied an exclusion threshold of 75%. The two excluded participants exhibited congruence rates of 52% and 57%, respectively. Two additional participants were excluded because they experienced substantial difficulty learning and performing the task and discontinued the experiment midway.

All participants provided written informed consent prior to the experiment. Participants were compensated at a rate of $30 per hour for time spent in the scanner and $20 per hour for training sessions, with an additional performance bonus of up to $30.

### 4.3 Behavioral sensitivity to subgoal progress rates

We tested subgoal-rate sensitivity in an exploratory multinomial choice model conditional on the selected goal. We included recorded, noncompletion fMRI trials with at least two unfinished resources required by the selected goal and a choice of one of those resources (6,234 choices from 29 participants). The choice set comprised those unfinished resources. A shared coefficient captured resource success probability across the three goals. Goal-specific nuisance terms captured resource-specific categorical progress, repetition of the preceding resource choice, and participant-by-resource preferences. The latter received a weak ridge penalty (0.01) to stabilize separation; the rate coefficient was unpenalized.

To adjust for parent-goal rates, we defined a full-goal rate as ∑_*r*_ *q*_*r*_*/* ∑_*r*_ (*q*_*r*_*/p*_*r*_), where *q*_*r*_ is the required resource count and *p*_*r*_ its recorded success probability, and a remaining-goal rate by replacing requirements with remaining counts. Full-goal rate (linear and quadratic), remaining-goal rate, and total goal progress entered as resource-specific effects within each goal; trial-common effects cancel from the conditional likelihood. Exactly redundant columns were omitted. We computed participant-clustered sandwich covariance, summing each participant’s scores across all goals, with finite-sample correction and a *t*_28_ reference distribution. The pooled odds ratio per 10-percentage-point increase in resource success probability was 1.048 (95% CI 1.018–1.079; *p* = 0.0027). Results were similar with preference penalties of 0.001 and 0.1.

For Figure 3C, we set each candidate resource’s success probability to 0.6 or 0.4 while holding all other model covariates, including the goal-rate controls, at their observed values. We averaged predictions across candidates within trials, trials within participants, and participants equally. Confidence intervals used the delta method and the clustered coefficient covariance. Because goal-rate summaries depend on resource probabilities, these predictions are conditional statistical contrasts rather than physically independent manipulations. They do not control unmeasured learning history or establish causal effects.

To quantify the descriptive association between accumulated subgoal progress and selection in Figure 3E, we compared selection probabilities at zero versus two collected resources for subgoals requiring three items. We used recorded noncompletion trials, conditional on selection of the parent goal, and calculated resource-selection probabilities within participant, resource, parent-goal, block-type, and progress cells. We retained only participant–resource–parent-goal–block-type combinations observed at both progress levels (566 matched combinations across 29 participants). We calculated the two-minus-zero probability difference within each matched combination, averaged these differences equally within each participant, and then averaged equally across participants. The 95% confidence interval was obtained from the 2.5th and 97.5th percentiles of 10,000 bootstrap resamples of participants, with replacement. This descriptive comparison does not adjust for choice history or other covariates.

### 4.4 Computational model: hierarchical TD-momentum

In [1], we introduced the construct ‘goal progress momentum’ to account for persistence patterns in extended goals, where

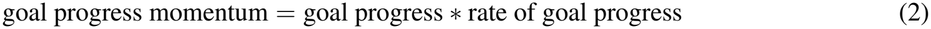

In [1, 3], we showed that pursuing goals while optimizing for goal progress momentum in the task can produce similar persistence patterns seen in humans pursuing extended goals. We also introduced an algorithm, TD-momentum, that can estimate the *rate of goal progress* through experience using a temporal difference learning rule. In hierarchical TD-momentum, momentum computations facilitate at both goal and subgoal persistence choices.

#### Goal and subgoal progress momentum

We define goal progress momentum for a goal *g, Q*_*g*_ at time *t* as follows:

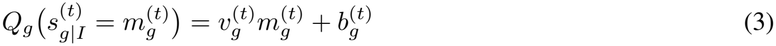

where *s*_*g*|*I*_ indicates the state of the goal given the inventory, *m*_*g*_ is the fractional progress accrued in the goal, *v*_*g*_ is the parameter for the rate of goal progress, and *b*_*g*_ is the baseline progress rate for the goal. The baseline parameter, *b*_*g*_, ensures the goal progress momentum is updated through experience even when the current progress in the goal is zero. Here, both *v*_*g*_ and *b*_*g*_ are updated from experience in progressing with the goal. *v*_*g*_ is computed for the overall goal, without considering individual resource availabilities specifically. Thus, momentum is a parsimonious computation that allows for approximation of potential for goal completion without the need to track individual resource probabilities.

The subgoal progress momentum, *Q*_*sg*_, is defined as follows:

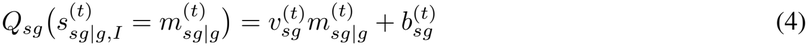

where *s*_*sg*|*g,I*_ is the state of the subgoal given the goal and the inventory, *m*_*sg*|*g*_ indicates the fractional progress of the subgoal in the goal, *v*_*sg*_ is the parameter for subgoal progress rate and *b*_*sg*_ is the baseline subgoal progress rate.

#### Updating goal and subgoal progress momentum

For the chosen goal (G) and subgoal (SG), we updated the momentum prediction errors after observing the resource outcome as follows:

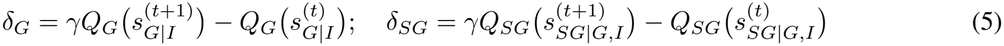

where 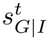 is the state of inventory at time *t*. The state advances by one resource if participants receive a resource in the round (positive prediction errors), or stays in the same state if they receive none (negative prediction errors).

Goal and subgoal progress momentum parameters are updated through a gradient descent of parameters in the value function as follows:

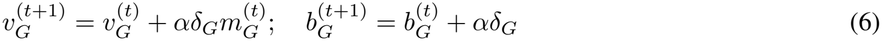

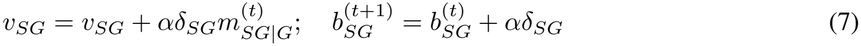

When participants make progress in a subgoal after selecting a goal, they make progress not only in the chosen goal but also in an alternate goal that relies on the same subgoal. We posited that the updating of momentum of unchosen goals could also be influencing subsequent goal selection.

We considered the variant of TD-momentum that incorporated cross-goal transfer (TD-momentum-alt-goal) where we updated the momentum of the unchosen alternate goal that made progress on account of shared subgoals.

#### 4.4.1 A hierarchical goal selection algorithm

We hierarchically modeled choices in individual trials as stay/ switch from goals and subgoals.

##### Goal selection

Individual goal values are computed using the momentum algorithm. The advantage of the current goal, *A*_*G*_, over its alternatives is computed as follows:

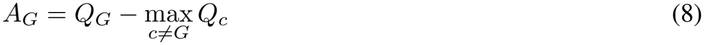

The agent chooses to stay on the current goal with a probability *p*_stay;*G*_,

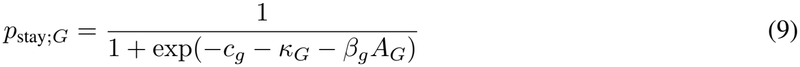

where *c*_*g*_ is the goal switching cost, and *β*_*g*_ is the inverse temperature. *κ*_*G*_ is the choice kernel where commitment towards the goal increases the more it is chosen in the past, as updated through the delta-rule,

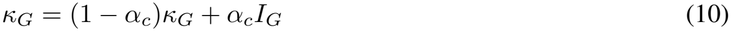

where *I*_*G*_ is the indicator that the goal is chosen in the round.

When the agent decides to switch away from the current goal with probability (1 − *p*_*stay*_), it selects a new goal from the two alternate goals depending on the values of the two alternate goals 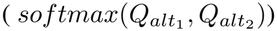

##### Subgoal selection

Subgoal values are computed given the goal, assuming a hierarchical selection algorithm. The advantage of the current subgoal over its alternatives is computed from individual subgoal values as follows:

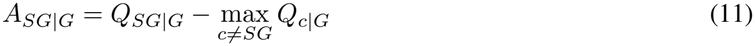

The agent chooses to stay on the current subgoal with a probability *p*_stay;*SG*|*G*_,

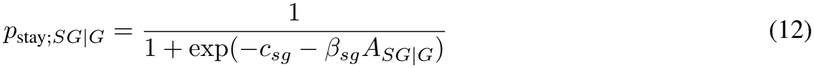

where *c*_*sg*_ is the subgoal switching cost.

#### 4.4.2 Alternative hypotheses

We proposed the following alternative accounts for goal and subgoal selection in the task, reproduced from [3], to compare with our hierarchical momentum model.

1. **Prospective agent:** The preference for progress can be optimal in agents that discount their future rewards. We constructed a prospective agent that optimizes for discounted expected returns in the game. The prospective agent maintains a running estimate of resource probabilities and estimates the future prospects of goal and subgoal completion using hyperbolic discounting. The agent updates the belief about the resource probabilities using a delta learning rule:

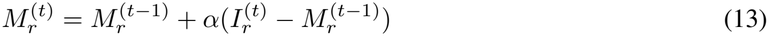

where 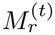 is the belief estimate of the probability of obtaining a specific resource *r* at time *t*, and 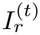 is the indicator function which is 1 if the resource is given in a particular round. *α* is the learning rate of the agent. The agent models the completion of each subgoal as a stochastic process. At each attempt, the subgoal advances with probability *M*_*r*_, where *r* denotes the resource. The simulation proceeds recursively until the subgoal (a specific target number for the resource *r*) is completed or until a maximum of 25 attempts is reached. The value of pursuing a given subgoal in a goal is given as follows:

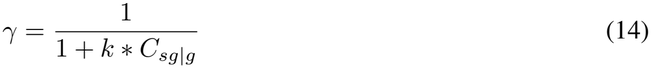

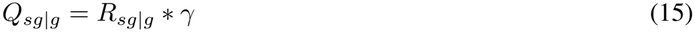

where *C*_*s*|*g*_ is the number of rounds that the stochastic simulation process estimates would be needed to finish the subgoal given a goal, *γ* is the hyperbolic discount factor parameterized by *k, Q*_*sg*|*g*_ is the value of the subgoal given the specific goal, *R*_*sg*|*g*_ is the reward for subgoal completion. We assumed *R*_*sg*|*g*_ to be identical across subgoals. We compute the overall prospective value for the goal based on the estimate of the number of attempts it takes to complete the goal as follows:

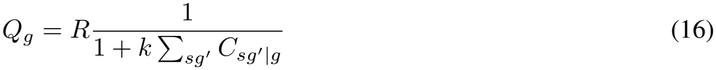

where *R* is the goal completion reward identical for all goals. 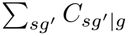 gives the number of rounds needed to finish all subgoals, and therefore the overall goal. If a specific goal has many resources already filled, the number of rounds it would take to finish pending subgoals, and then the overall goal is lower, making the goal value higher. Thus, the prospective agent gives a preference for progress when valuing goals and subgoals.
2. **TD-persistence:** TD-persistence algorithm samples resources to infer the dominant goal and persists with it until the block shifts, and repeats the process when a new block begins. TD-persistence estimates resource probabilities (*M*_*r*_) through experience, just like the prospective agent (Equation 13). Goal value is estimated as the minimum resource bottleneck faced by a specific goal as follows:

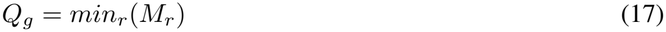

Subgoal value is estimated as its resource probability.

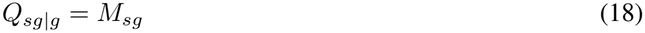
3. **Mixing strategies at levels of hierarchy:** We considered the possibility of a combination of strategies for goal and subgoal selection. We included agents that, for instance, use TD-momentum for goal selection and use prospective computations for the subgoal agent (TD-momentum(G)-prospective(SG)).
4. **Retrospective:** We defined a retrospective algorithm that values goals and subgoals based on the number of resources needed for completion. It does not take into account the resource probabilities, so its value is related only to progress in goals and subgoals.

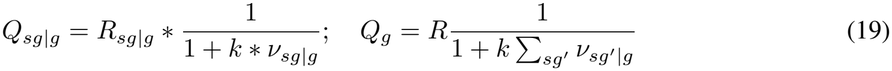

where *ν*_*s*|*g*_ is the number of resources needed for the subgoal *sg* to be completed. Goal and subgoal choices are made as per the hierarchical goal selection algorithm.
5. **Progress:** While the retrospective algorithm values the count of resources remaining for completion, the *progress* model values fractional progress in goals and subgoals. This specifically dissociates subgoal value as defined by the retrospective agent, as subgoals in different goals have different requirements.

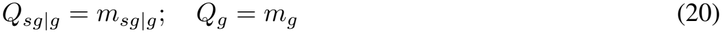

where *m*_*sg*|*g*_ is the fractional progress of subgoal *sg* in goal *g, m*_*g*_ is the fractional progress of *g*.
6. **Resources**: The *resources* model deviates from the hierarchical goal selection algorithm. The model finds the easiest-to-attain resources and pursues them till the resource inventory limit is reached before moving to the next one.

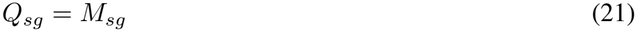

Here, the subgoal value is not conditioned on the goal. Goals are selected with a value based on how close they are to completion: *Q*_*g*_ = *m*_*g*_, where *m*_*g*_ is fractional progress. Goal selection does not play any role in resource selection, and therefore, there is no hierarchy. We included a choice kernel parameter to ensure perseveration of goal and subgoal selections.

Model comparisons and model and parameter recovery analyses are reported in the Supplementary Materials.

### 4.5 fMRI: data acquisition

Neuroimaging data were acquired at the Caltech Brain Imaging Center (Pasadena, CA) using a Siemens Prisma 3T scanner with a 32-channel radio frequency coil. The whole-brain functional scans were collected with a multi-band echo-planar imaging (EPI) sequence with the following parameters: 72 slices per volume, a repetition time (TR) of 1.12 s, an echo time (TE) of 30 ms, multi-band acceleration of 4, a 54^*°*^ flip angle, a field of view (FoV) of 192 × 192 mm, a 96 × 96 matrix, and 2 mm isotropic resolution. After each run, positive and negative polarity, single-band EPI-based field maps were collected using similar parameters to the functional sequence, but with a TR of 5.13 s, a TE of 41.40 ms, and a 90^*°*^ flip angle. T1- and T2-weighted structural images were collected for all participants, either at the end of the session or in an earlier session. Both types of structural images were collected with a 230 × 230 mm FoV, a 256 × 256 matrix, and 0.9 mm isotropic resolution. The T1-weighted images were acquired with a TR of 2.55 s, a TE of 1.63 ms, an inversion time of 1.15 s, and an 8^*°*^ flip angle. The T2-weighted images were acquired with a TR of 3.2 s, a TE of 564 ms, and a 120^*°*^ flip angle.

### 4.6 fMRI: data preprocessing

Results included in this manuscript come from preprocessing performed using fMRIPrep 22.1.1 [47], which is based on Nipype 1.8.5 [48].

#### Preprocessing of B0 inhomogeneity mappings

A B0 fieldmap was estimated from the phase difference between two consecutive gradient-recalled echo (GRE) acquisitions. The resulting phase map was unwrapped using prelude (FSL 6.0.5; [49]). Additionally, a B0 fieldmap was estimated using topup FSL 6.0.5 based on two echo-planar imaging (EPI) reference scans with opposing phase-encoding directions.

#### Anatomical data preprocessing

Structural MRI data were preprocessed using fMRIPrep. T1-weighted (T1w) images were corrected for intensity non-uniformity using `N4BiasFieldCorrection` implemented in ANTs (v2.3.3; [50, 51]) and used as the anatomical reference throughout preprocessing. Skull stripping was performed using the `antsBrainExtraction.sh` workflow with the OASIS30ANTs template. Brain tissue segmentation into cerebrospinal fluid (CSF), white matter (WM), and gray matter (GM) was performed using FAST in FSL (v6.0.5). Cortical surface reconstruction was carried out using `recon-all` in FreeSurfer (v7.2.0; [52]). Spatial normalization to MNI152NLin2009cAsym standard space was performed using nonlinear registration with `antsRegistration` (ANTs v2.3.3).

#### Functional data preprocessing

Functional MRI data were preprocessed using fMRIPrep. For each of the six functional runs, a reference BOLD volume and corresponding skull-stripped image were generated from the single-band reference images. Head-motion correction was performed using MCFLIRT in FSL (v6.0.5; [53]), yielding six motion parameters (three translations and three rotations). Fieldmap-based susceptibility distortion correction was applied by aligning the estimated fieldmap to the EPI reference image using rigid-body registration.

Functional images were co-registered to the T1w anatomical image using boundary-based registration implemented in FreeSurfer’s `bbregister` with six degrees of freedom [54]. Functional data were subsequently normalized to MNI152NLin2009cAsym standard space using the transforms estimated during anatomical preprocessing.

Several nuisance regressors were extracted from the preprocessed BOLD data, including framewise displacement (FD), DVARS, and global signal estimates from CSF, WM, and whole-brain masks. Component-based noise correction (CompCor; [55]) regressors were additionally computed following high-pass filtering (128 s cutoff). Temporal CompCor (tCompCor) components were derived from the top 2% most variable voxels within the brain mask, whereas anatomical CompCor (aCompCor) components were estimated separately within CSF and WM masks. For each decomposition, principal components explaining up to 50% of variance within the nuisance mask were retained.

Motion and physiological nuisance regressors were expanded to include temporal derivatives and quadratic terms. Volumes exceeding 0.5 mm framewise displacement or 1.5 standardized DVARS were identified as motion outliers. Additional nuisance regressors were estimated from signals along the edge of the brain using principal component analysis.

Preprocessed BOLD time series were resampled into MNI152NLin2009cAsym standard space using a single interpolation step that combined all spatial transforms. Volumetric resampling was performed using `antsApplyTransforms` with Lanczos interpolation, while surface resampling was performed using `mri_vol2surf` in FreeSurfer.

Further details regarding preprocessing workflows are available in the fMRIPrep documentation.

### 4.7 fMRI: model-based analyses

To identify neural correlates of our computational model variables, we constructed whole-brain general linear models (GLMs) using Nilearn [56]. For each participant, six run-wise GLMs were estimated, including regressors of interest derived from the computational model along with task-related and nuisance regressors. This yielded run-specific statistical parametric maps for each model variable. To obtain a single within-subject estimate per variable, we combined run-wise contrast effect-size and variance images using a fixed-effects model, producing subject-level contrast maps. We included the following regressors in a single GLM.

At the group level, subject-specific contrast maps were entered into a one-sample GLM implemented in Nilearn, and the resulting statistics were converted to Z scores. Positive clusters were defined using a cluster-forming threshold of *Z >* 3.0. Cluster-level family-wise error correction was performed using FSL’s `cluster` tool (version 6.0.5; [49]), retaining clusters with corrected *p <* 0.05. Spatial smoothness and search volume were estimated from the group-level residual images within the gray-matter mask using FSL’s `smoothest`, with *n* − 1 residual degrees of freedom.

### 4.8 fMRI: neural model comparisons

We evaluated how well computational estimates of chosen-goal value predicted vmPFC activity in 29 participants. Candidate encoding models comprised the seven computational models in Table 1 and a learned progress-rate comparator derived from the alternative-goal-learning momentum model. Each candidate contributed three value or rate signals, corresponding to goal selection, action selection, and outcome, which were convolved with the canonical SPM hemodynamic response function and entered jointly with separate coefficients. Behavioral parameters were fixed at their participant-specific fitted estimates. A task-only model provided the common predictive baseline.

For each participant, we extracted the mean BOLD time series from a spherical vmPFC region of interest with a radius of 5 mm centered at MNI coordinates (−2, 40, −4). This center corresponds to the central vmPFC peak reported in the meta-analysis of subjective value by Clithero and Rangel [13], which identified reliable value-related activity across tasks and reward modalities. We selected this location to compare competing accounts of chosen-goal valuation in an independently localized value-related region. Using the same literature-defined center and 5-mm radius for all candidates ensured that the models predicted an identical regional BOLD signal without defining the ROI center from the present model-comparison effects.

Non-steady-state volumes and volumes with framewise displacement exceeding 0.5 mm were excluded using identical criteria across models. BOLD was expressed as percent signal change relative to the mean of the retained volumes within each run. A discrete cosine high-pass filter with a cutoff of 1*/*128 Hz was applied to the response and predictors on the retained scans (TR = 1.12 s).

All models included the same task regressors: unmodulated goal-selection and action-selection events with durations defined by the observed reaction times, outcome events lasting 2.25 s, recorded goal-completion events, and intervals containing unrecorded trials. Additional unmodulated events at each task epoch identified trials eligible for the candidate signals. All task regressors were convolved with the canonical SPM hemodynamic response function. Each encoding model included an unpenalized intercept and was estimated using ridge regression.

We report predictive performance under leave-one-run-out cross-validation, which trained on five runs and predicted the remaining run. Each of the six runs was tested once. Within every outer training set, inner leave-one-training-run-out cross-validation selected the ridge penalty from *λ* ∈ {0, 10^*−*4^, 10^*−*3^, 0.01, 0.1, 1, 10} by minimizing pooled held-out mean squared error. The fitting objective was mean squared error plus 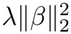, with numerical ties resolved in favor of the larger penalty. Event amplitudes were centered and scaled separately by epoch using training events, and design columns were standardized using training scans. Constant and exactly redundant columns were removed using the training design, retaining shared task predictors before candidate predictors. These steps were repeated within each inner fold, and all prediction coefficients were estimated exclusively from training BOLD.

For each participant, candidate model, and cross-validation scheme, we pooled held-out squared errors across folds and calculated the log ratio of the candidate model’s mean squared error to that of the task-only baseline. Group scores were obtained by averaging these log ratios with equal weight across participants; lower scores indicated better predictive performance. Model differences were assessed using two-sided paired *t*-tests on participant-level log-ratio differences. Reported *p*-values retain Holm correction across the full set of 108 comparisons performed (36 model pairs across three cross-validation schemes), including additional within-session and cross-session analyses not presented here. The neural scores in Table 1 summarize joint prediction across the three task epochs under leave-one-run-out cross-validation.

### 4.9 fMRI: Bayesian model selection

To formally adjudicate between competing computational models, we performed voxelwise Bayesian model comparison using SPM25 [57]. At the first level, subject-specific general linear models were estimated using SPM’s variational Bayesian framework. For each participant, six runs were modeled within a single design matrix. Model estimation used SPM’s Bayesian GLM implementation, which estimates voxelwise posterior parameter distributions and log model evidence (LogEv) maps under spatial priors on regression coefficients and autoregressive noise modeling. Analyses were restricted to anatomically defined masks to focus model comparison on regions implicated in value representation. For each subject and each candidate model, voxelwise LogEv images were computed.

At the group level, random-effects Bayesian Model Selection (RFX BMS) was conducted across subjects using SPM’s Bayesian model comparison framework [58]. For each voxel within the mask, LogEv maps from all competing models were entered into a hierarchical random-effects analysis to estimate posterior model probabilities and exceedance probabilities, accounting for inter-individual heterogeneity in model expression. Posterior probability maps thus quantify, at each voxel, the probability that a given computational model provides the best explanation of the observed neural data relative to the alternatives.

### 4.10 fMRI: individual differences

To examine whether regional activity was associated with stable individual differences in switching behavior, we related each participant’s mean ROI contrast estimate to their overall switching tendency across the task. For each subject, fixed-effects contrast estimates were extracted from subject-specific first-level GLM contrast images and averaged within anatomically or functionally defined ROIs, yielding a single mean beta estimate per participant for each contrast of interest. Behavioral goal- and subgoal-switching rates were computed across all runs as the proportion of trials on which a switch occurred. Relationships between ROI activation and switching behavior were assessed across participants using Spearman rank correlation. This analysis tested whether between-subject differences in regional activation magnitude were associated with individual differences in switching propensity.

## Acknowledgments

We thank Mike Tyszka for his invaluable support during fMRI data acquisition. We also thank Antonio Rangel, Colin Camerer, Caltech SDN graduate program students, and O’Doherty lab members for their valuable feedback and support throughout the development of the manuscript. SA & JOD are supported by grants from ARO MURI project W911NF2110328, National Institute of Mental Health, and the T. & C. Chen Center for Social & Decision Neuroscience.

## Data and code availability

The analysis code and figure-generation scripts are available at https://github.com/asneha213/progress-momentum. The repository includes a guide to the pipeline organization, execution order, dependencies, and cache locations. Participant behavioral records and task designs are included in the repository under `data/`, using numeric study identifiers. fMRI images, fMRIPrep derivatives, fitted GLMs, and generated analysis caches will be made available shortly alongside a companion paper. The full game, including instructions, training tasks, and the scanner version of the experiment, will be available online shortly.

## Appendix A Computational modeling

**Figure A1:**
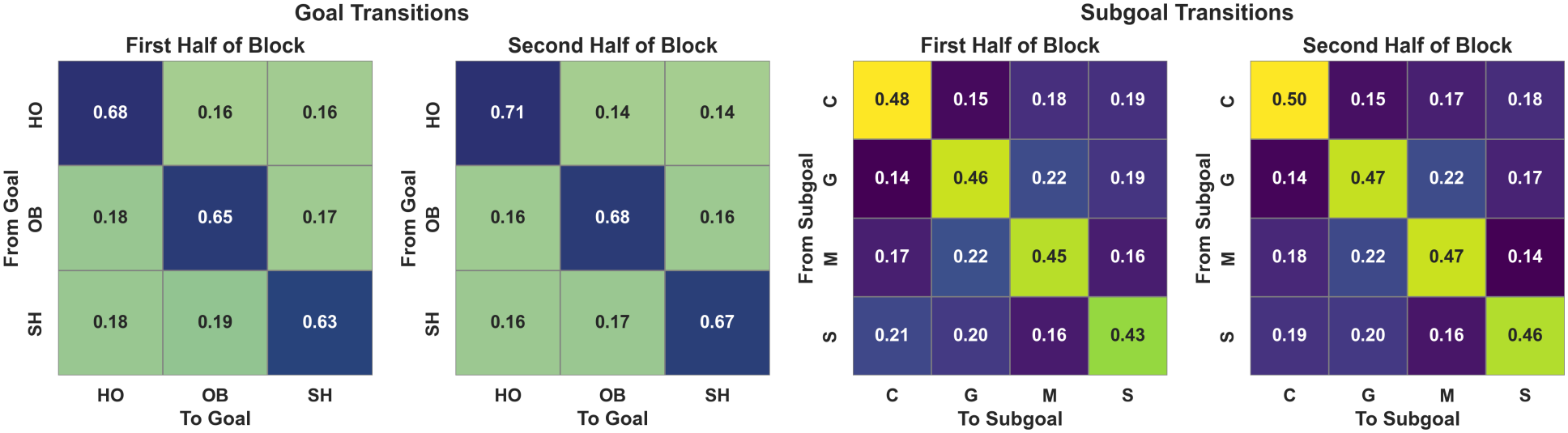
Participants’ transitions between goals across successive rounds in first and second halves of blocks

### A.1 Model Comparisons

We contrasted the momentum model with the alternative hypotheses described in Methods: Alternative hypotheses. We optimized the model parameters to maximize the aggregate likelihood of goal and subgoal choices made by the participants. We corrected for model complexity using the Akaike Information Criterion (AIC) and the Bayesian Information Criterion (BIC) metrics. The momentum-based algorithms applied to both goal and subgoal selection provide a better fit for the aggregate choice likelihood over the alternative hypotheses (Table 1). The momentum model equipped with cross-goal transfer best accounted for the choices in the experiment.

### A.2 Model and parameter recovery

For parameter recovery analysis, we sampled 500 parameter vectors from a range of parameters (*α* ∈ [0, 1], *c*_*g*_ ∈ [−1, 1], *c*_*sg*_ ∈ [−1, 1], *β*_*g*_ ∈ [0, 10], *β*_*sg*_ ∈ [0, 10], *γ* ∈ [0.6, 1.0], *α*_*c*_ ∈ [0, 1]). We generated synthetic behavior for each parameter vector using the TD-momentum-learn-alt-goal model and recovered the parameters by fitting the model to the simulated data. We optimized both the likelihoods of selection of the goals and subgoals while fitting the data. We plotted the fitted parameters and the generated parameters and reported correlations. Most of the parameters are recoverable with high correlation coefficients (see Figure A2). However, low discount factors closer to 0.5 do not recover well; the discount factors of the participant fits are mostly in the range [0.9, 1.0], so we considered the range [0.6, 1.0] for parameter recovery.

We note that learning rate, choice kernel, and goal switching costs show biases in parameter recovery. There is an underestimation of the learning rate and an overestimation of the choice kernel in parameter recovery. We tried eliminating the choice kernel, which did not improve the recovery of the learning rate but rather reduced the recoverability of other parameters. We employed the model with the best overall recovery among the model variants tested.

We performed a model recovery analysis on the competing models. We sampled 100 random parameter vectors from parameter ranges described above. For each of the algorithms described in the manuscript, we generated choice data using the sampled parameters. We then fit the generated data to each of the models and identified the winning model through BIC score comparisons. We plotted the confusion matrices where the rows correspond to the simulated model and the columns correspond to the recovered model. The left confusion matrix indicates the probability of the fitted model given the simulated model, whereas the right matrix indicates the probability of the simulated model given the fitted model (see Figure A3).

**Figure A2:**
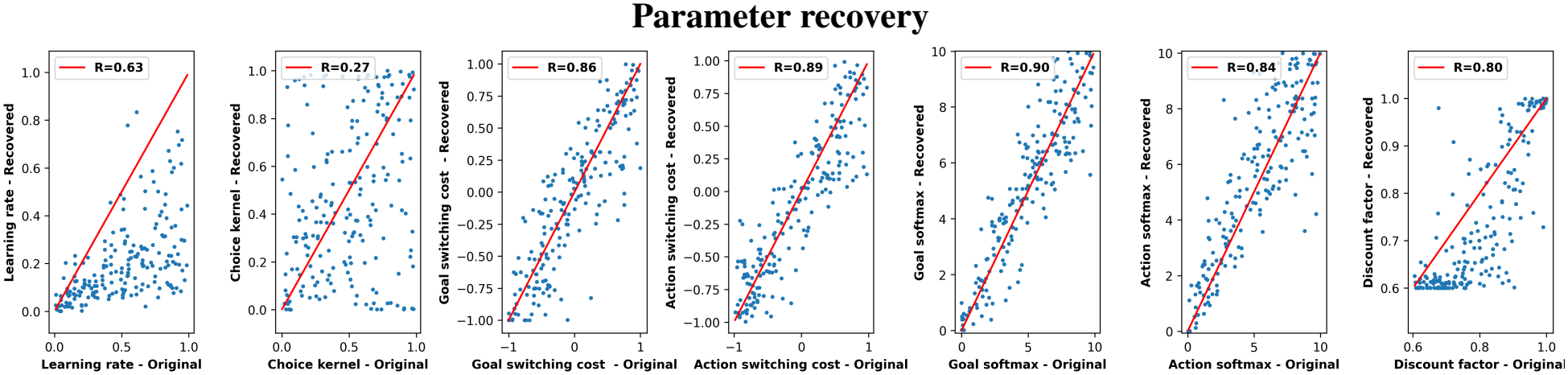
TD-momentum algorithm parameters recovered from independent simulations of behavior. Learning rate shows bias in recovery, and the choice kernel recovery is lower, yet significant. All other parameters recovered well.

**Figure A3:**
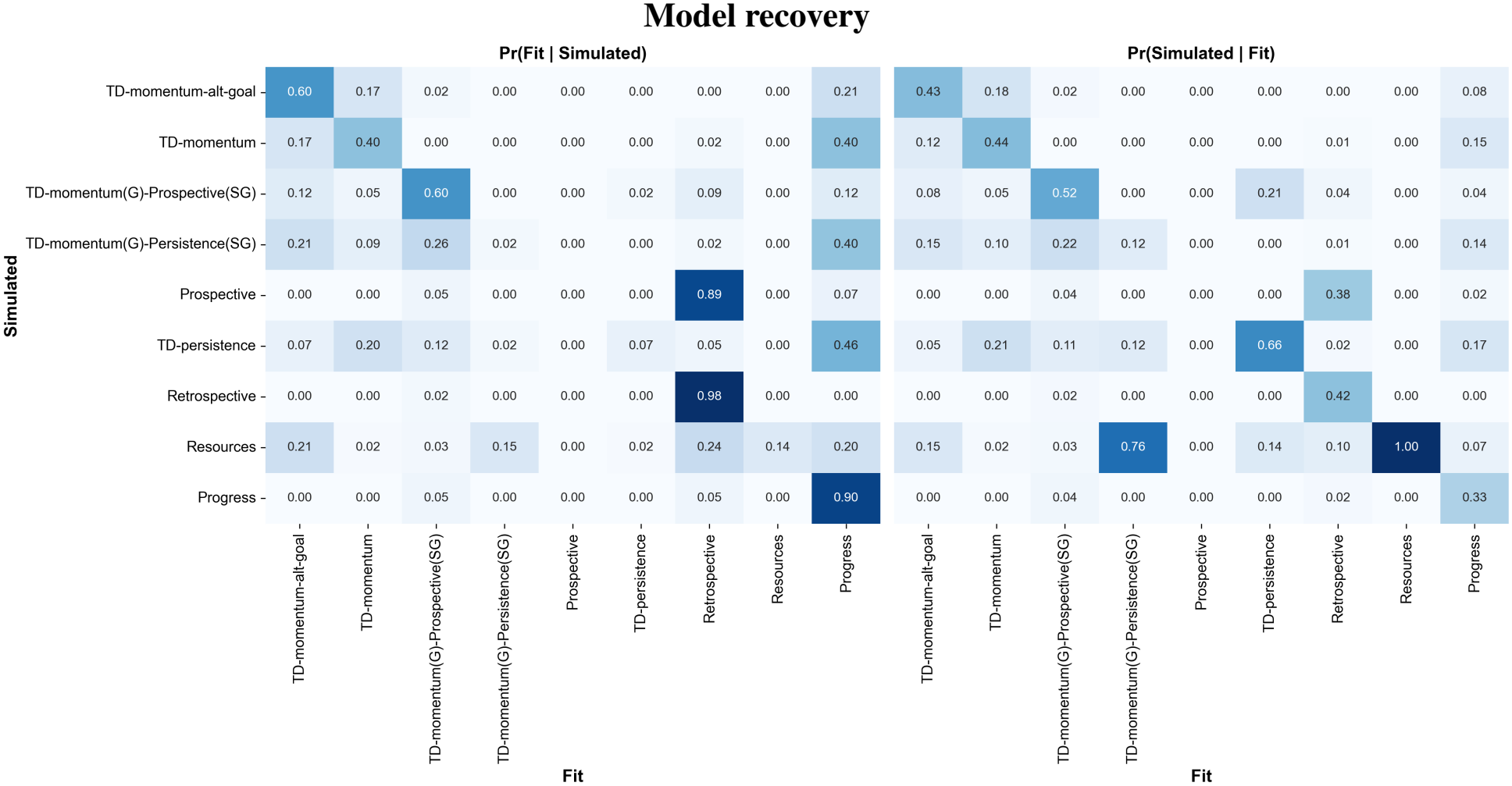
Model recovery of candidate computational hypotheses. TD-momentum-alt-goal and TD-momentum differ little in implementation and hence display confusion among the two. Both models, however, showed some interference with the progress model. The three momentum variants: TD-momentum-alt-goal, TD-momentum, TD-momentum-prospective showed good recovery, while other hypotheses interfered with each other. Final model used in the neural analysis is TD-momentum-alt-goal.

**Table A1:** Correlations between fitted momentum-model parameters and individual behavioral measures.

| **Behavior** | **Parameter** | **Correlation** | **p-value** |
|---|---|---|---|
| Number of goal switches | Goal switching cost (*c<sub>g</sub>*) | 0.84 | < 10<sup>−6</sup> |
| Number of subgoal switches | Subgoal switching cost (*c<sub>sg</sub>*) | 0.70 | < 10<sup>−6</sup> |
|  | Goal switching cost (*c<sub>g</sub>*) | 0.77 | < 10<sup>−6</sup> |
| Proportion of dominant choice | Gamma (*γ*) | 0.65 | < 0.0001 |
|  | Goal softmax (*β<sub>g</sub>*) | 0.44 | < 0.05 |
|  | Action softmax (*β<sub>a</sub>*) | -0.41 | < 0.05 |
| Dominant choice change proportion in high-vs-low | Gamma (*γ*) | 0.55 | < 0.01 |
|  | Learning rate (*α*) | 0.36 | < 0.05 |

**Figure A4:**
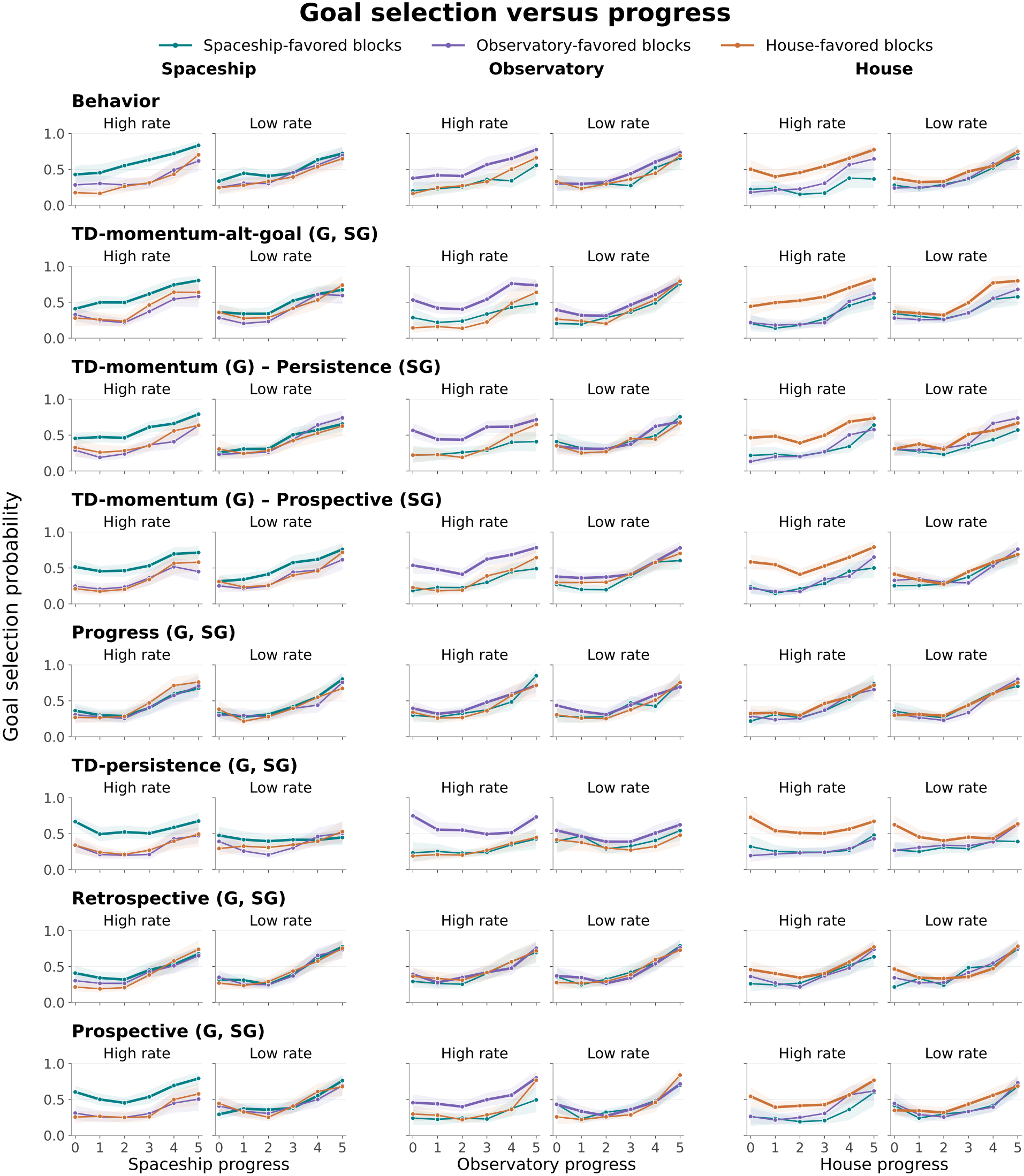
Goal selection as a function of progress: behavior and computational models. Observed behavior is followed by simulations of the first seven models in Table 1, in table order; the Resources model is not shown. Columns pair high- and low-rate environments for each goal. Colors identify the favored goal; thicker curves indicate the plotted goal’s favored environment. Curves show participant means and shading indicates pointwise 95% participant-bootstrap intervals (29 participants; 10,000 resamples). Each model uses one seeded forward simulation per participant from saved fits.

**Figure A5:**
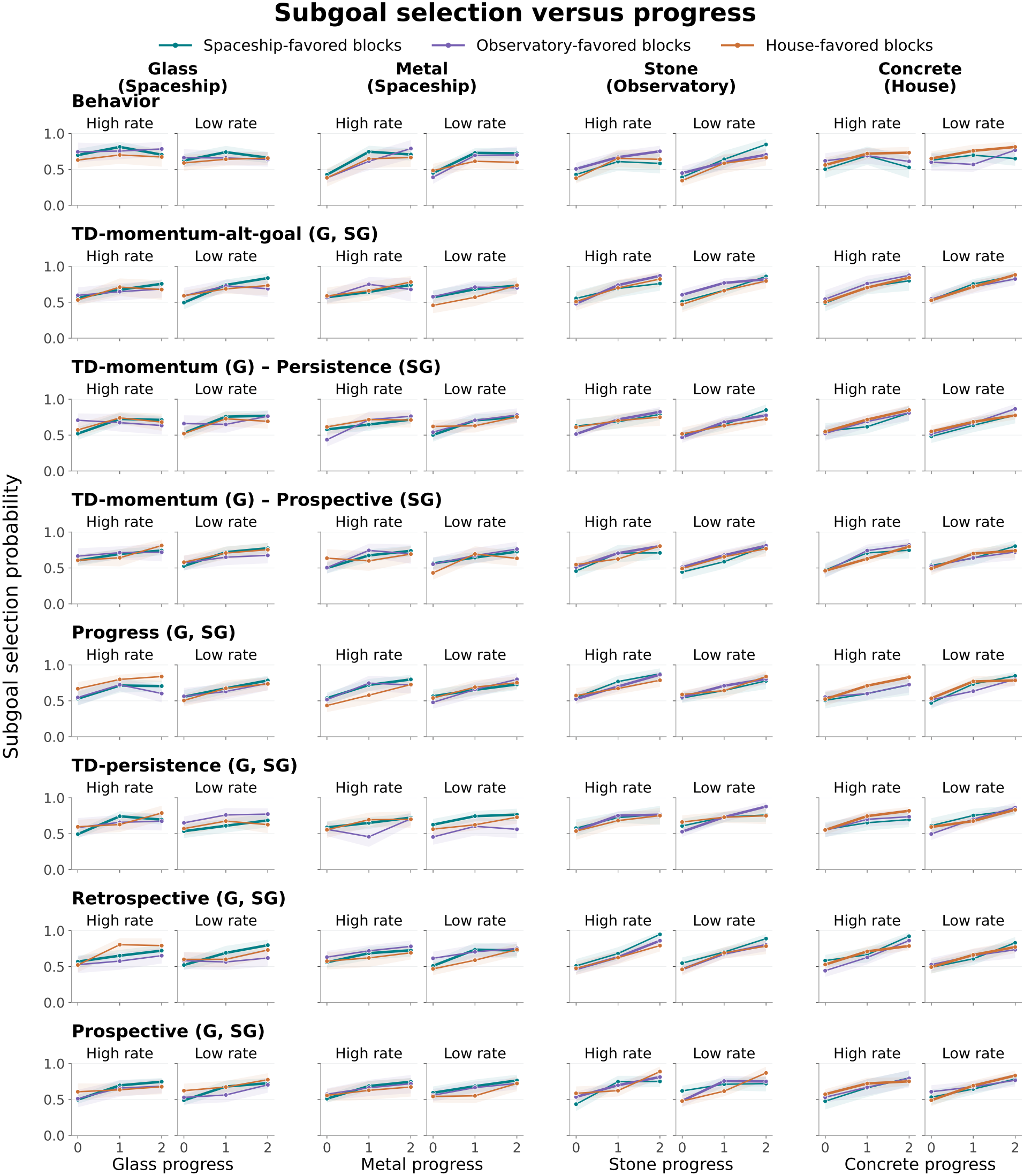
Subgoal selection as a function of progress: behavior and computational models. Rows and colors follow Figure A4. Selection probabilities are conditional on the chosen parent goal and exclude completed candidate subgoals. Columns pair high- and low-rate environments for glass and metal (spaceship), stone (observatory), and concrete (house). Thicker curves indicate environments favoring the parent goal. Shading indicates pointwise 95% participant-bootstrap intervals. Model intervals reflect participant variation within the simulated trajectories, not parameter uncertainty or repeated-simulation variability.

**Figure A6:**
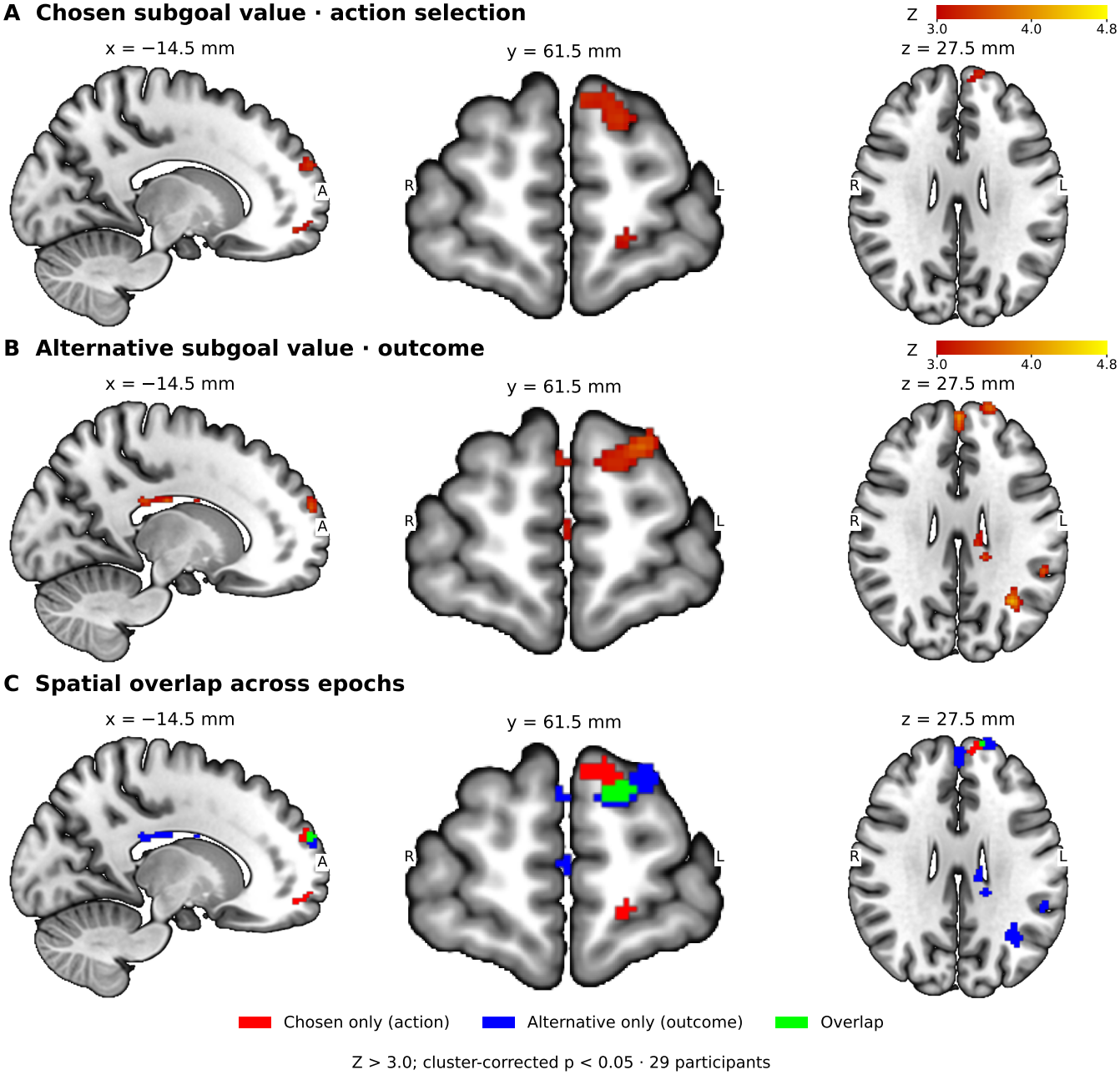
Spatial relationship of chosen and alternative subgoal value signals across task epochs. **A**. Chosen subgoal value at action selection. **B**. Alternative subgoal value at outcome. Maps show positive clusters surviving the supplied cluster-level correction (cluster-forming *Z >* 3.0, cluster *p <* 0.05; *n* = 29), with a common *Z* display range. **C**. Overlay of the thresholded maps: red, chosen/action only; blue, alternative/outcome only; green, shared voxels (24 voxels; 192 mm^3^). This is descriptive cross-epoch spatial overlap, not a formal conjunction or a significant chosen-versus-alternative contrast. Coordinates are in MNI space.

**Figure A7:**
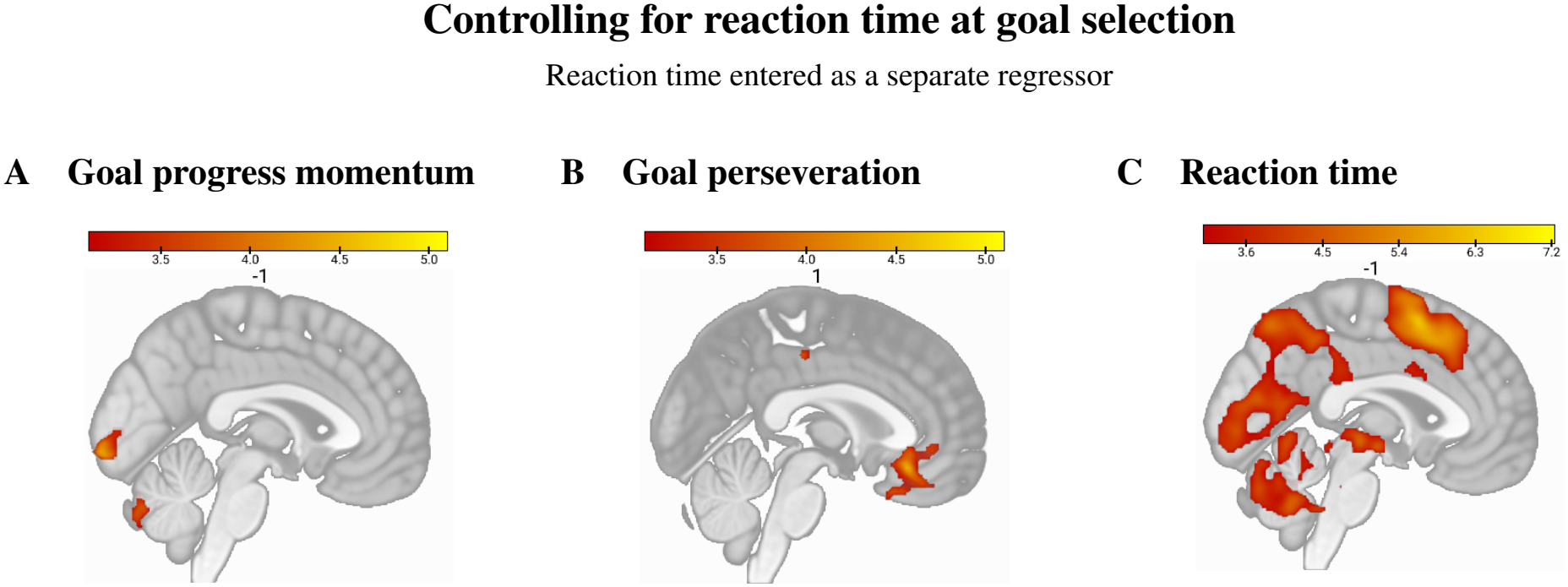
Goal-selection signals with reaction time modeled separately. Group-level maps for **A**, chosen goal progress momentum; **B**, chosen goal perseveration (choice kernel); and **C**, goal-selection reaction time. Reaction time is included as a separate regressor rather than used as the event duration. The original statistical maps and their individual color scales are retained; numbers above the brain images indicate sagittal slice coordinates in mm.

## Notes

https://github.com/asneha213/progress-momentum

### Competing Interest Statement

The authors have declared no competing interest.

